# Metastatic-state dependence on the NONO RNA-binding protein regulon drives metastatic angiogenesis in breast cancer

**DOI:** 10.64898/2026.12.14.773800

**Authors:** Alexandra M. Pinzaru, Anna M. Reinehr, Balaji Santhanam, Panos Oikonomou, Maria C. Passarelli, Isabelle Liu, Anthea F. Lovisa, Alon Millet, Wenbin Mei, Heather Karner, King F. Yambire, Xuhang Liu, Hani Goodarzi, Saeed Tavazoie, Sohail F. Tavazoie

**Affiliations:** Laboratory of Systems Cancer Biology, The Rockefeller University, New York, NY, USA; Faculty of Medicine, University of Münster, Münster, Germany; Department of Biological Sciences, Columbia University, New York, NY, USA; Department of Systems Biology, Columbia University, New York, NY, USA; Department of Biochemistry and Biophysics, Columbia University, New York, NY, USA; Department of Biochemistry & Biophysics, University of California San Francisco, San Francisco, CA, USA; Arc Institute, Palo Alto, CA, USA; Department of Medicine, Memorial Sloan Kettering Cancer Center, New York, NY, USA

## Abstract

During cancer progression, rare cancer subpopulations acquire extreme transcriptional states enabling successive stages of metastasis. We hypothesized that as cancer cells traverse distinct microenvironmental niches, they become selectively dependent on post-transcriptional regulators for establishing expression programs that overcome stage-specific pressures. We identified gene modules regulated by specific RNA-binding proteins (RBPs) whose presence in tumor data associated with reduced breast cancer patient survival and performed *in vivo* pooled CRISPR screens targeting human RBPs in a breast cancer progression model. Integrating experimental and computational findings identified NONO as an RBP on which highly metastatic cells develop a state-dependent reliance. NONO depletion suppressed metastasis more effectively in highly metastatic cells than in isogenic poorly metastatic counterparts. NONO drove IGFBP2 and VEGFA expression, enhanced metastatic angiogenesis, and promoted metastatic outgrowth of disseminated cells. Such metastasis-specific regulons create emergent vulnerabilities in advanced disease, offering therapeutic precision against the most lethal phase of cancer.

**IMPACT STATEMENT:** Integrated patient-cohort module analysis and *in vivo* pooled CRISPR screening identify the RNA-binding protein NONO as a metastasis-state dependency that drives metastatic angiogenesis, revealing a stage-specific therapeutic vulnerability in advanced breast cancer.

## INTRODUCTION

Cancer cells progress through various stages en route to metastatic colonization of end-organs. These stages include primary tumor growth, intravasation into the circulation, vascular survival and dissemination, extravasation into distant organs, and end-organ colonization (Gerstberger et al. 2023). The tumor microenvironmental pressures present at each stage select cancer subpopulations with gene expression programs that allow such cells to overcome local tissue barriers such as immune surveillance, vascular deformation, nutrient scarcity, and others (Lehuede et al. 2016; Cambria et al. 2024). Because many of these pressures that are present at earlier stages such as the primary tumor site also exist at subsequent stages, gene expression programs retained from earlier stages can prove advantageous to cells at subsequent stages (Ramaswamy et al. 2003; Lawson et al. 2015; Nguyen et al. 2016). It could also be the case that unique selective pressures inherent to later stages of metastatic progression, such as organ metastatic colonization, require cells to induce expression of new sets of genes that were not required at earlier stages, due to differences in the cellular, metabolic, or matrix composition of tissue microenvironments (de Visser and Joyce 2023; Lambert et al. 2024; Riaz et al. 2024; Sanghvi et al. 2024; Winkler et al. 2024).This would be expected to lead to induction of gene regulatory programs that would emerge at metastatic sites relative to primary tumor sites and require enhanced activity of specific gene regulatory factors.

Post-transcriptional regulatory mechanisms have emerged as critical mediators of metastatic gene expression programs, with microRNAs and RNA-binding proteins having been shown to play critical roles in metastatic programs (Tavazoie et al. 2008; Pencheva and Tavazoie 2013; Fish et al. 2016; Markopoulos et al. 2017; Pereira et al. 2017; Wang et al. 2022; Bradley and Anczukow 2023; Sell et al. 2023; Harrison-Oakes et al. 2026). While there is extensive literature on roles of microRNAs in eliciting pro-metastatic post-transcriptional gene expression programs (Pencheva and Tavazoie 2013; Markopoulos et al. 2017; Sell et al. 2023), less is known about the roles of RNA-binding proteins (RBPs) in metastatic progression. RBPs are a diverse class of proteins that associate with RNA molecules to regulate virtually every step of RNA metabolism, including mRNA splicing, polyadenylation, stability, localization, and translation, thereby shaping post-transcriptional gene expression programs in cells. There are more than 1,500 known RNA-binding proteins encoded in the human genome (Gerstberger et al. 2014; Gebauer et al. 2021), the majority of which are poorly characterized with respect to their specific regulatory roles and contributions to disease.

We hypothesized that cancer cells with high metastatic colonization capacity may evolve a state-specific dependence on certain RBPs as post-transcriptional regulators and be more reliant on such regulators than cells with reduced capacity for metastatic colonization. As a result, loss of such a regulator would have a greater effect on more advanced, metastatic colonization-competent cells relative to cancer cells less efficient at metastatic colonization. Since metastasis is a major determinant of cancer outcomes (Mani et al. 2024), we developed a computational framework to detect RBP regulatory perturbations that strongly predict patient survival, allowing us to nominate likely metastasis-specific post-transcriptional regulators. To computationally identify potential candidate regulatory factors, one could search for alterations of individual genomic loci of master molecular regulators, such as transcription factors (TFs) and RNA-binding proteins, to stratify patient risk. However, we have previously shown that gene modules representing coordinated biological activities provide significantly stronger prognostic capacity across cancer cohorts (Santhanam et al. 2023). A module of an RBP, for example, would represent the set of transcripts directly bound by an RBP, as identified through biochemical methods. Using this module as a “readout” of the activity of the RBP in patient tumors is highly informative as it represents the activity of the RBP, encapsulating protein levels, post-translational modifications of the RBP that may enhance its activity, and localization of the RBP to the cellular site where the RBP may, for example, modulate transcript stability. In contrast, mRNA expression levels of the RBP may fail to capture relevant information, as they do not indicate whether the RBP is optimally expressed at the protein level, is functionally active, or is properly localized. Thus, by using modules as readouts of RBP activity, one can better infer the functional activity of the RBP than expression alone.

We assessed the correlations of approximately 400 annotated RBPs with cancer survival for multiple cancers and generated a catalog of RBP-controlled gene expression modules prognostic of cancer survival in several datasets. This catalog is made publicly accessible to the research community through a web-based interface available at: https://alonmillet-cancer-module-perturbations.share.connect.posit.cloud/. We complemented this in silico analysis with a series of *in vivo* CRISPR/Cas9-mediated pooled genetic screens targeting all predicted RBPs in xenograft models of human breast cancer progression and metastasis. Our experimental metastasis assays identified non-POU domain containing octamer-binding protein (NONO) as being required for efficient breast cancer metastatic colonization by human breast cancer cells with high metastatic potential but not required by isogenic poorly metastatic breast cancer cells. NONO, also known as p54nrb, is part of the *Drosophila* behavior/human splicing (DBHS) multifunctional protein family involved in a variety of processes related to gene regulation, from gene transcription to pre-mRNA splicing, nuclear retention of mRNAs, transcript stability, and DNA damage repair (Knott et al. 2016). NONO has pleiotropic effects on gene expression in various cancers, which are mediated via its distinct molecular binding partners (Ronchetti et al. 2024). By integrating data from modified enhanced crosslinking and immunoprecipitation (eCLIP) for NONO (Van Nostrand et al. 2016; Karner et al. 2026) with transcriptomics and experimental metastasis data following NONO depletion in highly versus poorly metastatic human breast cancer cells, we identified an unexpected role for NONO as a promoter of metastatic angiogenesis in the distal organ. Further functional assays revealed that NONO promotes expression of pro-angiogenic factors VEGFA (Apte et al. 2019) and IGFBP2, a known driver of metastatic tumor angiogenesis (Png et al. 2011; Li et al. 2020).

## RESULTS

### Dysregulation of post-transcriptional regulatory modules predicts patient survival

To systematically search for gene expression regulators that may contribute to metastatic progression, we computationally analyzed publicly available gene expression data in The Cancer Genome Atlas (TCGA). Systematic analyses comparing primary tumors and matched normal tissues from multiple TCGA patient cohorts revealed that RBPs are more likely to be significantly up-regulated in primary tumors than TFs (Figure 1A, Figure 1–figure supplement 1). Moreover, we found that gene expression modules controlled by RBPs are significantly more dysregulated than TF-controlled gene expression modules in most cancers (Figure 1–figure supplement 2). We thus hypothesized that gene sets (modules) consisting of RBP targets may provide prognostic utility in cancers, and that perhaps like TFs (Santhanam et al. 2023), they may serve as more effective prognostic markers than their upstream regulators.

**Figure 1:**
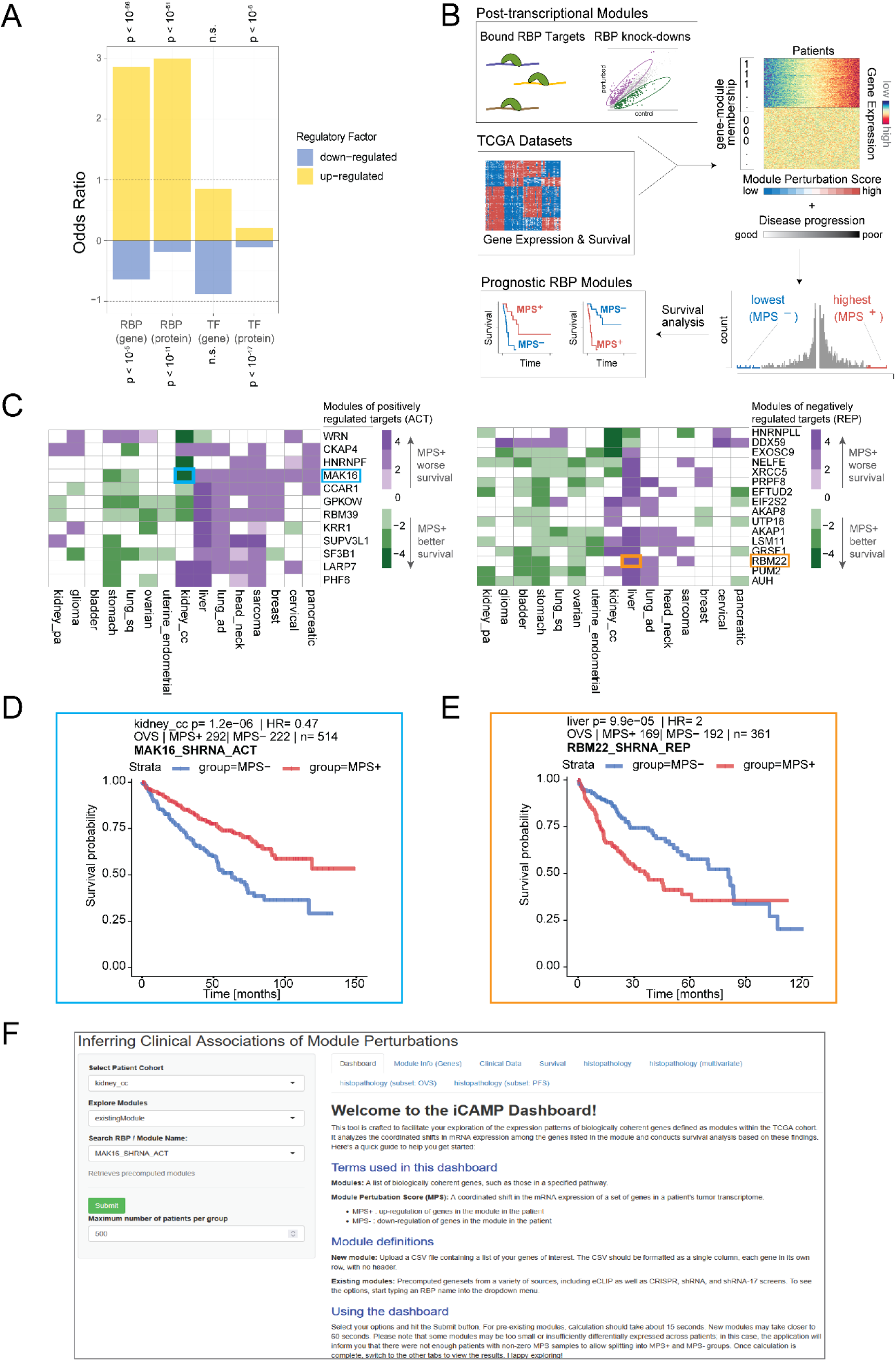
Gene-expression modules controlled by RBPs are predictive of survival outcomes in cancer. **(A)** Analysis of gene-expression levels in the pan-cancer TCGA database for RNA-binding proteins (RBPs) and transcription factors (TFs). The enrichment (or depletion) of differentially expressed RBPs and TFs in tumors relative to normal tissue that are significantly up- (yellow/positive values; fold-change > 1.25) and down-regulated (blue/negative values; fold-change < -1.25) (fdr < 0.01). Significance of enrichment (or depletion) in protein-coding genes is indicated (Fisher’s exact test) and the odds ratio (log-scale) is shown on the Y-axis. **(B)** Schematic of the computational approach to define gene-expression modules controlled by RBPs that are predictive of cancer survival. **(C)** Standardized significance of MPS-based overall patient survival (Wald statistic) of activated (left panel) and repressed (right panel) targets of RBPs are shown across cancers (columns). RBP-associated modules recurrently prognostic in 5 or more cancers are grouped together based on regulon similarity (Frey and Dueck 2007). Rows are labeled using RBPs associated with exemplar modules. For each module, patients in a cohort were stratified into MPS^+^ and MPS^−^ groups to quantify survival differences between the two groups. Positive (or negative) values indicate worse (or better) survival of patients in the MPS^+^ group. Examples highlighted in the blue and orange boxes are detailed in panels D and E, respectively. **(D)** Kaplan-Meier overall survival curves for kidney renal clear cell carcinoma (kidney_cc) patients stratified by the perturbation score of the MAK16_SHRNA_ACT module (positively regulated / activated targets derived from *MAK16* knockdown). Patients with a high score (MPS⁺, red; n = 292) show significantly better survival than those with a low score (MPS⁻, blue; n = 222); HR = 0.47, p = 1.2 × 10^-6^. **(E)** Kaplan-Meier overall survival curves for liver cancer patients stratified by the perturbation score of the RBM22_SHRNA_REP module (negatively regulated / repressed targets derived from *RBM22* knockdown). Patients with a high score (MPS⁺, red; n = 169) show significantly worse survival than those with a low score (MPS⁻, blue; n = 192); HR = 2, p = 9.9 × 10^-5^. **(F)** Screenshot of iCAMP, an interactive Shiny application for exploring module perturbations and their clinical associations across different TCGA cancer cohorts. Users select a patient cohort, choose a precomputed module or upload a custom gene set, and run module perturbation scoring and survival analysis on demand; results are displayed across tabs for module composition, clinical data, survival, and histopathology.

To assess the effects of RBP-mediated gene regulation, we utilized a large compendium of data on RBP binding, as well as the transcriptional consequences of depleting RBPs (ENCODE project) (Van Nostrand et al. 2020). We assembled 1431 RBP-associated modules from 401 RBPs and specifically focused on 1273 modules with at least 25 genes but fewer than 4500 genes (Supplementary table X0). We included two types of post-transcriptional gene modules: 101 modules derived from CLIP data representing RBP-bound transcripts of genes, and 1172 modules derived from RBP knockdowns representing transcriptional signatures split into modules of positively and negatively regulated genes (Methods; Van Nostrand et al. 2020). To evaluate the effect of post-transcriptional modulation on patient survival, we leveraged our recently published information-theoretic framework that captures the prognostic potential of biologically coherent sets of genes (modules) (Santhanam et al. 2023) across cancer cohorts (Figure 1B). To quantify the amplitude and direction of dysregulation in any given module, we defined a statistical measure based on signed mutual information in each patient’s primary tumor transcriptome from TCGA. We call this measure module perturbation score (MPS), which can be interpreted as the coordinated shift in the mRNA expression of RBP-associated genes in a patient’s tumor. Using MPS to stratify patients with ‘activated’ and ‘repressed’ modules, we used our previously described computational schema with extensive randomization tests to discover robust prognostic post-transcriptional cancer modules for all cancer cohorts analyzed (Santhanam et al. 2023).

Consistent with previous observations on TFs and oncogenes (Santhanam et al. 2023), we found that changes in RBP-related gene modules in primary tumors were significantly more effective at stratifying patient survival outcomes, when compared to individual RBP gene expression changes in the vast majority of the TCGA cohorts (Figure 1–figure supplement 3). While a subset of RBP-associated modules was prognostic in specific cancers, others were recurrently prognostic across multiple cancers, suggesting that their RBP regulators may potentially be involved in broader mechanisms of cancer progression. Overall, 246 out of 1273 post-transcriptional modules were significantly prognostic for patient survival in 3 or more cohorts out of 27 analyzed for both overall survival (OVS) and progression-free survival (PFS) (Cox *p*-value < 0.05 and Kaplan-Meier *p*-value < 0.05) (Supplementary table X1). These modules were in turn grouped into clusters based on the similarities between their module memberships (Frey and Dueck 2007), exemplars of which are shown in Figure 1C. These included several modules of RBPs involved in mRNA processing steps, such as splicing and regulation of mRNA stability (e.g. RBM39, HNRNPLL, PRPF8, and PUM2; Figure 1–figure supplement 4), consistent with previous studies highlighting the importance of mRNA processing in cancer (Goodarzi et al. 2015; Kurtovic-Kozaric et al. 2015; Anczukow and Krainer 2016; Xu et al. 2021). We also identified RBP-controlled modules with prognostic capacity in cancer types not previously linked to specific RBPs. An example of a novel post-transcriptional prognostic module was a signature composed of genes positively regulated (activated) by MAK16 – a conserved nucleolar 60S ribosomal-subunit assembly factor required for large-subunit rRNA maturation (Kater et al. 2017; Duppe et al. 2025), with no reported role in kidney cancer. The significant activation of this module (MAK16_SHRNA_ACT) was associated with positive prognosis in patients with kidney renal clear cell carcinoma (Kaplan-Meier, p = 1.2 × 10^-6^, hazard ratio = 0.47; Figure 1D). Another example of a novel prognostic module was a signature comprised of the negatively regulated (repressed) targets of RNA binding motif protein 22 (RBM22), which is involved in pre-mRNA splicing (Soubise et al. 2022; Hou et al. 2024) and has not been reportedly linked to liver cancer. The significant activation of this module (RBM22_SHRNA_REP) specified negative prognosis in patients with liver cancer (Kaplan-Meier, p = 9.9 × 10^-5^, hazard ratio = 2; Figure 1E). More broadly, members of these recurrent regulatory modules are highly enriched for processes known to be dysregulated in cancer including angiogenesis, apoptosis & cell death, cell cycle, cell proliferation, epithelial-mesenchymal transition, chromatin remodeling and histone modifications (Supplementary table X2).

Taken together, our preliminary results reinforce an emerging picture in which widespread post-transcriptional regulation leads to modulation of cancer signaling and effector pathways whose states in the primary tumors of individual patients are prognostic for survival outcomes. These prognostic cancer modules provide the community with a powerful resource to generate clinically informative and interpretable models of patient risk relating to RNA biology. To support such studies by the community, we developed an easy-to-use interactive web-based interface (https://alonmillet-cancer-module-perturbations.share.connect.posit.cloud/; Figure 1F). This tool could be used to assess the prognostic potential of post-transcriptional modules, as well as any provided gene set, across cancer cohorts. Our tool also provides clinical context associated with survival data, such as patient clinical information, patient sub-groups, and multivariate analysis with respect to age, stage and histological types (where such data is available) (Figure 1–figure supplement 5).

### An *in vivo* genetic screen highlights RNA-binding proteins relevant to breast cancer

We next sought to complement the computational analysis on RBP-associated modules in cancer with an experimental approach that would functionally test the impact of disrupting specific RBPs on tumor growth and metastasis. For this purpose, we designed a custom single-guide RNA (sgRNA) library that targeted 1,536 RBPs in the human genome, which we termed a “pan-RBP” library, and used it to perform an *in vivo* genetic screen in a mouse model of breast cancer. Briefly, after transduction of the MDA-MB-231 triple negative breast cancer (TNBC) line with the pan-RBP sgRNA library, we injected the edited cells into the mammary fat pads of immunodeficient NSG mice and assessed sgRNA levels in primary tumors and lung metastatic nodules via next-generation sequencing after 10 weeks (Figure 2A). Disruption of RBPs that promote tumor growth was expected to result in depletion of sgRNAs targeting such RBPs in tumors, while sgRNAs targeting RBPs with tumor suppressor functions were expected to become enriched. Similarly, disruption of RBPs necessary for metastasis was expected to cause depletion of guide RNAs targeting those RBPs in lung metastatic nodules, while guide RNAs targeting RBPs with metastasis suppressor functions were expected to become enriched (Supplementary table X3).

**Figure 2:**
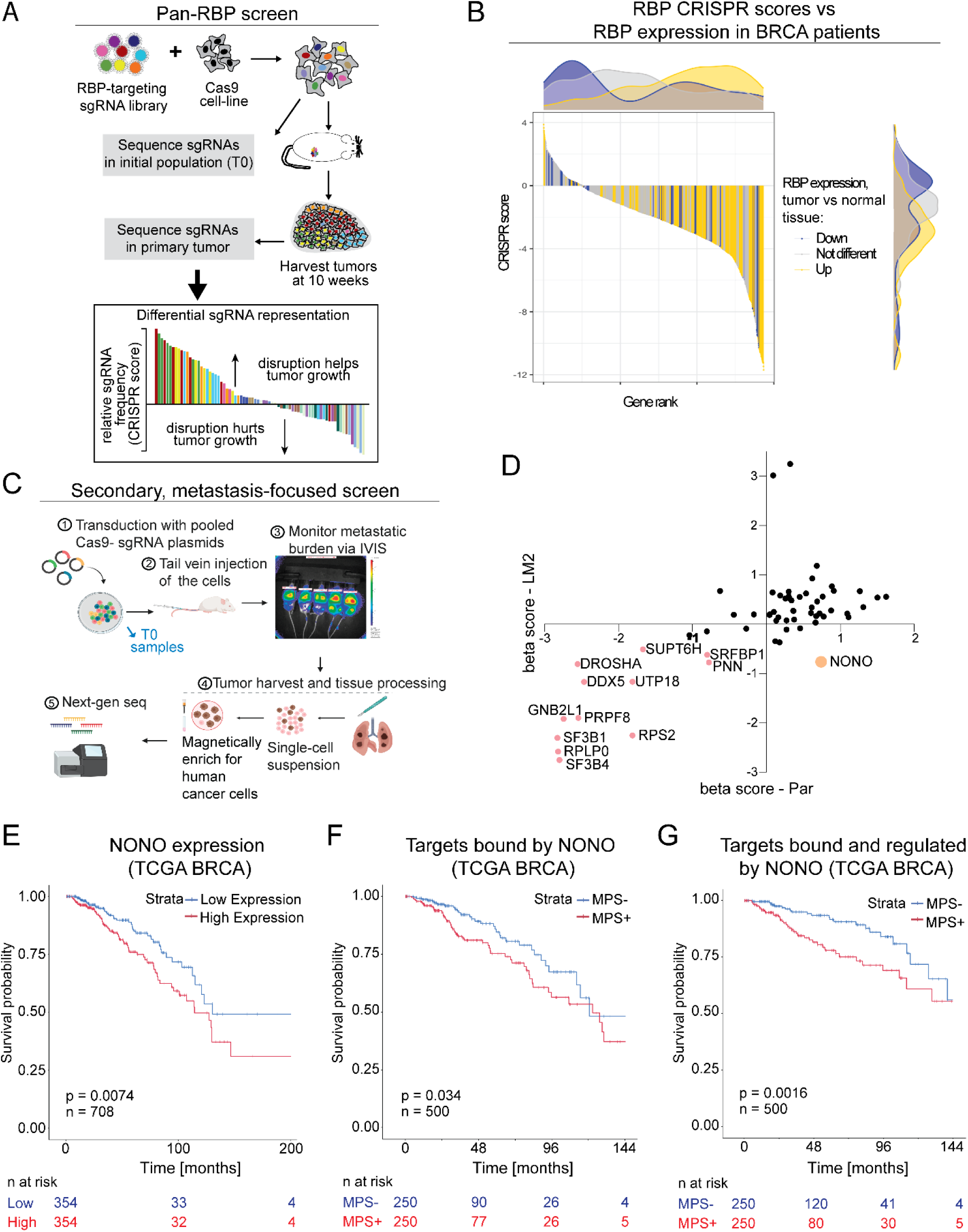
A series of in vivo CRISPR screens identifies RBPs relevant for breast cancer progression. **(A)** Experimental strategy for an *in vivo* pan-RBP CRISPR/Cas9 screen targeting all predicted RBPs in the human genome. MDA-MB-231 cells expressing Cas9 were transduced with a pooled sgRNA library targeting RBPs and were injected into the mammary fat pads of NSG mice. The sgRNA frequency in primary tumor samples harvested at 10 weeks was compared to the sgRNA frequency in the initial population to derive CRISPR scores. **(B)** Results of the genome-wide pan-RBP screen showing the effect of CRISPR gene disruptions (Y-axis) on tumor growth in mouse xenografts. A positive CRISPR score implies RBP loss-of-function helps primary tumor growth. Each bar corresponds to a gene, and its color indicates the direction of regulation in transcriptomic and proteomic analyses of tumor-normal comparisons in breast cancer patients (up-regulated: yellow, down-regulated: blue). Genes showing discordant trends between transcriptomic and proteomic analyses are indicated in grey. **(C)** Experimental strategy for a secondary, metastasis-focused *in vivo* CRISPR/Cas9 screen targeting RBPs derived from integrating the results of the pan-RBP screen and computational data of RBPs whose modules are prognostic for survival. MDA-MB-231 parental and MDA-MB-231-LM2 cells were transduced with a pooled sgRNA library and injected into the tail veins of NSG mice. At endpoint, the tumor cells from lung nodules were retrieved and the sgRNA frequency in lung metastatic nodules was determined using next-generation sequencing. **(D)** Results of the metastasis-focused CRISPR screen showing the gene scores (beta scores) in the MDA-MB-231 parental (Par) versus the highly metastatic MDA-MB-231-LM2 (LM2) cells. NONO is highlighted in the lower, right quadrant as specifically promoting metastasis in the highly metastatic LM2 cells, but not the parental cells. **(E-G)** TCGA breast cancer cohort overall survival analyses stratified by NONO expression (E), stratified by the module perturbation scores (MPS) of targets bound by NONO (F), and stratified by the MPS of targets bound and regulated by NONO (G). MPS+ indicates activation of the module, i.e. a higher expression of genes in the module, and MPS- indicates repression of the module, i.e. lower expression of genes in the module.

Overlapping the primary tumor growth screen results with the specific RBP expression data at mRNA and protein levels from TCGA showed that the RBPs acting as tumor suppressors in our screen (positive CRISPR score) were significantly downregulated at both the RNA and protein levels in breast cancer samples compared to normal tissues (Figure 2B, blue; Supplementary table X4). In contrast, the majority of RBPs necessary for tumor growth in the screen (negative CRISPR score) were significantly upregulated in breast cancer samples compared to normal tissues (Figure 2B, yellow; Supplementary table X4). Lastly, most of the RBPs that were not consistently differentially expressed between breast cancer and normal tissues either had no effects or showed intermediate CRISPR scores (Figure 2B, grey; Supplementary table X4). Overall, we observed a significant correlation (Wilcoxon test; *p*-value < 2.8x10^-4^) between the RBP behavior in our primary tumor growth screen (i.e., tumor-suppressive vs tumor-promoting) and the differential expression levels of the respective RBPs in the patient tumor-normal comparisons (Figure 2–figure supplement 1). Moreover, by integrating the functional outcome of disrupting a specific RBP in the *in vivo* genetic screen with its expression levels in breast cancer patient samples, we were able to highlight a list of RBPs most likely to be relevant to breast tumor growth (Supplementary table X4).

### A secondary experimental metastasis screen identifies NONO as a candidate state-dependent promoter of breast cancer metastasis

As metastasis is the main determinant of patient survival in breast cancer (Mani et al. 2024), we next focused on identifying regulators of breast cancer metastasis. Our pan-RBP screen identified many potential metastasis promoters (Supplementary table X3). Notably, the top 20 hits included three core components of the polycomb repressive complex 2 (PRC2) – *EED, SUZ12*, and *EZH2* – which have been implicated in breast cancer progression and metastasis by multiple groups (Kleer et al. 2003; Yu et al. 2012b; Moore et al. 2013; Laugesen et al. 2016; Verma et al. 2022; Chaudhary et al. 2024; Goleij et al. 2025). To maximize our ability to identify *bona fide* metastasis promoters in breast cancer, we integrated complementary evidence from both the pan-RBP metastasis screen and the computational analysis of prognostic RBP modules. This strategy produced a refined shortlist of roughly 60 RBPs for a secondary, high-coverage experimental metastasis screen. Specifically, we selected 20 RBPs whose associated modules significantly and consistently predicted overall survival and progression-free survival in multiple cancer cohorts in TCGA. An additional 19 genes were chosen because their modules significantly and consistently predicted OVS and PFS in at least two cancer types, suggesting they may function as broader regulators of metastasis. The final 20 genes were drawn from the top 54 metastasis hits in the pan-RBP screen that were not already included in the first two groups, excluding known PRC2-related metastasis regulators (Supplementary table X5).

To perform the secondary screen, we transduced MDA-MB-231 cells (MDA-Par) and a highly metastatic derivative MDA-MB-231-LM2 (MDA-LM2; Minn et al. 2005) with the metastasis-focused sgRNA library targeting the 59 genes described above; we then injected the cells via tail vein in NSG mice at ∼1000x library coverage per mouse. We used 6 NSG mice per cell line and monitored the efficiency of injection using IVIS (*in vivo* imaging system) as the cells also expressed a luciferase reporter. In parallel, we froze down cells at > 1000x coverage, representing the initial timepoint (T0) samples. At the endpoint, we retrieved the breast cancer cells from lung metastatic nodules at high library coverage of at least 800x per mouse and used next-generation sequencing to determine the identities and counts of the guide RNAs (Figure 2C). Analysis of the screen data revealed a series of potential pro-metastatic RBPs in both cell lines, such as splicing factor 3b subunit 4 (*SF3B4*) and pre-mRNA processing factor 8 (*PRPF8*). Interestingly, non-POU domain containing octamer binding (*NONO)* was uniquely identified as a potential metastasis promoter in highly metastatic MDA-LM2 cells but not the isogenic parental cells based on the significant depletion of guides targeting it in the MDA-LM2 cells but not in the MDA-Par cells (Figure 2D; Supplementary table X6). Given the link between metastatic burden and breast cancer survival, we next investigated the effects of NONO levels on overall patient survival. We found that higher levels of NONO mRNA were associated with worse overall survival across multiple datasets (Figure 2E; Figure 2–figure supplement 2A). Moreover, we confirmed NONO-controlled modules that exhibited perturbed activity in breast cancer patients were also significantly associated with worse overall survival across multiple breast cancer datasets (Figure 2F-G for TCGA data; Figure 2–figure supplement 2B-C for METABRIC data). Overall, both our experimental metastasis screen and our in-silico analyses highlighted NONO as a potential metastasis promoter in breast cancer cells with high metastatic potential.

### NONO promotes metastasis specifically in highly metastatic human breast cancer cells

To test whether NONO has a pro-metastatic function specifically in highly metastatic breast cancer cells, we generated NONO knockdown (KD) cells using CRISPR interference (CRISPRi) in the poorly metastatic MDA-Par and its highly metastatic derivative MDA-LM2 cells (Figure 3A). We then intravenously injected the NONO KD and control cells into NSG mice via tail vein injection and assayed for lung metastatic colonization. We monitored progression of lung metastasis by measuring bioluminescent signals in the animals over time (Figure 3B,D), as well as by histological analysis of the lungs at the experimental endpoint (Figure 3C,E; Figure 3–figure supplement 1A-B). Our results revealed that NONO depletion significantly and substantially reduced lung metastasis in the highly metastatic MDA-LM2 cells (Figure 3B-C) but did not affect metastasis in the poorly metastatic MDA-Par cells (Figure 3D-E), suggesting a dependency of the MDA-LM2 cells on NONO for lung metastasis. Moreover, this effect was not due to impaired proliferation of the NONO KD cells, as NONO depletion did not impair proliferation of either cell line as monitored by Incucyte real time live-cell imaging (Figure 3–figure supplement 1C-D). To examine whether NONO might impact bone metastasis, we used caudal artery injections into NSG mice to analyze metastasis to the bone by the MDA-MB-468 TNBC line (Figure 3–figure supplement 2). NONO depletion with two distinct sgRNAs resulted in a consistent trend of reduced bone metastasis in the MDA-MB-468 xenografts. However, this difference did not reach statistical significance (p = 0.1527 (NONO sg1 vs. NC1) and p = 0.0765 (NONO sg3 vs. NC1); n=4-5 mice per group) (Figure 3–figure supplement 2).

**Figure 3:**
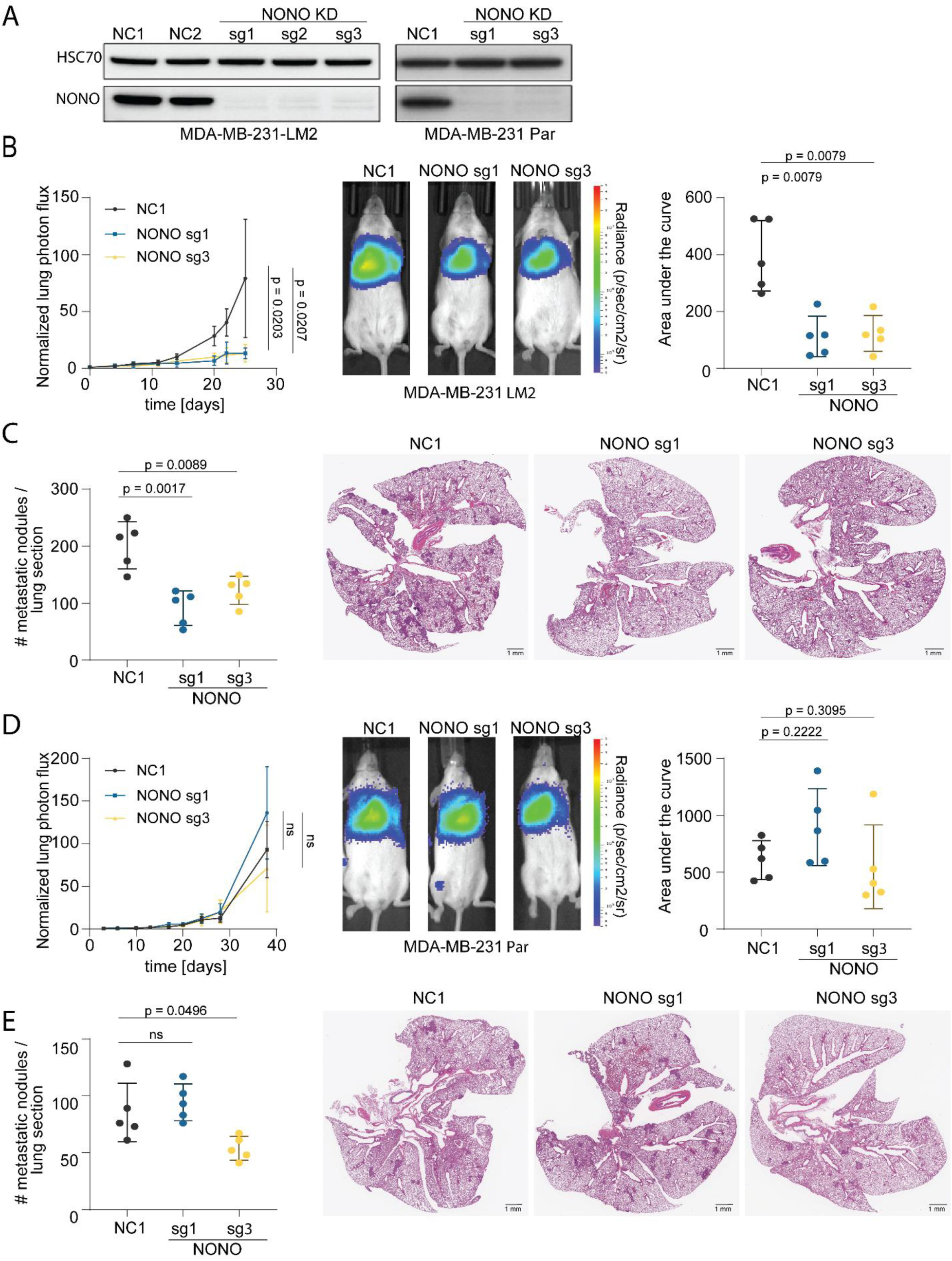
NONO acts as a metastasis promoter in highly metastatic breast cancer cells. **(A)** Western blots showing NONO levels in MDA-MB-231-LM2 (left) and parental (right) cells expressing dCas9-Zim3 and non-targeting control sgRNAs (NC1, NC2) or sgRNAs targeting NONO (sg1-3). **(B)** Bioluminescence imaging of lung colonization by MDA-MB-231-LM2 cells expressing control or sgRNAs targeting NONO, following tail vein injections. (Left) Plot showing the lung photon flux over time normalized to the bioluminescent signal measured on the day of the injection. (Middle) Representative images of the mice in different cohorts. (Right) Area under the curve (AUC) was computed for each mouse (n = 5/cohort +/- SD). Two-way ANOVA (time × NONO knockdown) was used for lung metastatic growth comparisons. AUCs were compared using a two-tailed Mann–Whitney U test. **(C)** Histological analysis (hematoxylin and eosin staining) of the lungs harvested at endpoint in the tail vein injection experiment in **B**. (Left) Quantification of the number of metastatic nodules per analyzed lung section (n = 5/cohort +/- SD). (Right) Representative images of the lung sections. Two-tailed Welch’s t-test was used to assess statistical significance. **(D)** Bioluminescence imaging of lung colonization by MDA-MB-231 parental (Par) cells expressing control or sgRNAs targeting NONO, following tail vein injections. (Left) Plot showing the lung photon flux over time normalized to the bioluminescent signal measured on the day of the injection. (Middle) Representative images of the mice in different cohorts. (Right) Area under the curve was computed for each mouse. Each cohort had an (n = 5/cohort +/- SD). Two-way ANOVA (time × NONO knockdown) was used for lung metastatic growth comparisons. AUCs were compared using a two-tailed Mann–Whitney U test. Error bars indicate standard deviations. **(E)** Histological analysis (hematoxylin and eosin staining) of the lungs harvested at endpoint in the tail vein injection experiment in **D**. (Left) Quantification of the number of metastatic nodules per analyzed lung section (n = 5/cohort +/- SD). (Right) Representative images of the lung sections. Two-tailed Welch’s t-test was used to assess statistical significance.

### NONO has differential RNA binding patterns in highly versus poorly metastatic breast cancer cells

Having established a role for NONO in promoting metastasis to the lung of highly metastatic breast cancer cells in our *in vivo* experiments, we next sought to decipher the downstream mechanisms that facilitate this phenotype. We performed a variant of enhanced crosslinking and immunoprecipitation (eCLIP) in MDA-LM2 and MDA-Par cells to identify the direct RNA binding targets of NONO (Figure 4A). We observed a very high concordance between the experimental replicates (Figure 4–figure supplement 1A-B). Moreover, NONO mainly bound pre-mRNAs, predominantly intronic regions (>50% of sites) and 5’ UTRs (>29% of sites) (Figure 4–figure supplement 1C), which is in line with previously described patterns of NONO binding (Zhang et al. 2023). We next focused on pinpointing differences between NONO binding in the two cell lines and identified close to 70,000 potential distinct NONO RNA binding sites between the poorly and highly metastatic breast cancer cells based on the cross-linking induced mutations sites (CIMS) profiles (FDR <0.01; Figure 4B) (Supplementary table X7).

**Figure 4:**
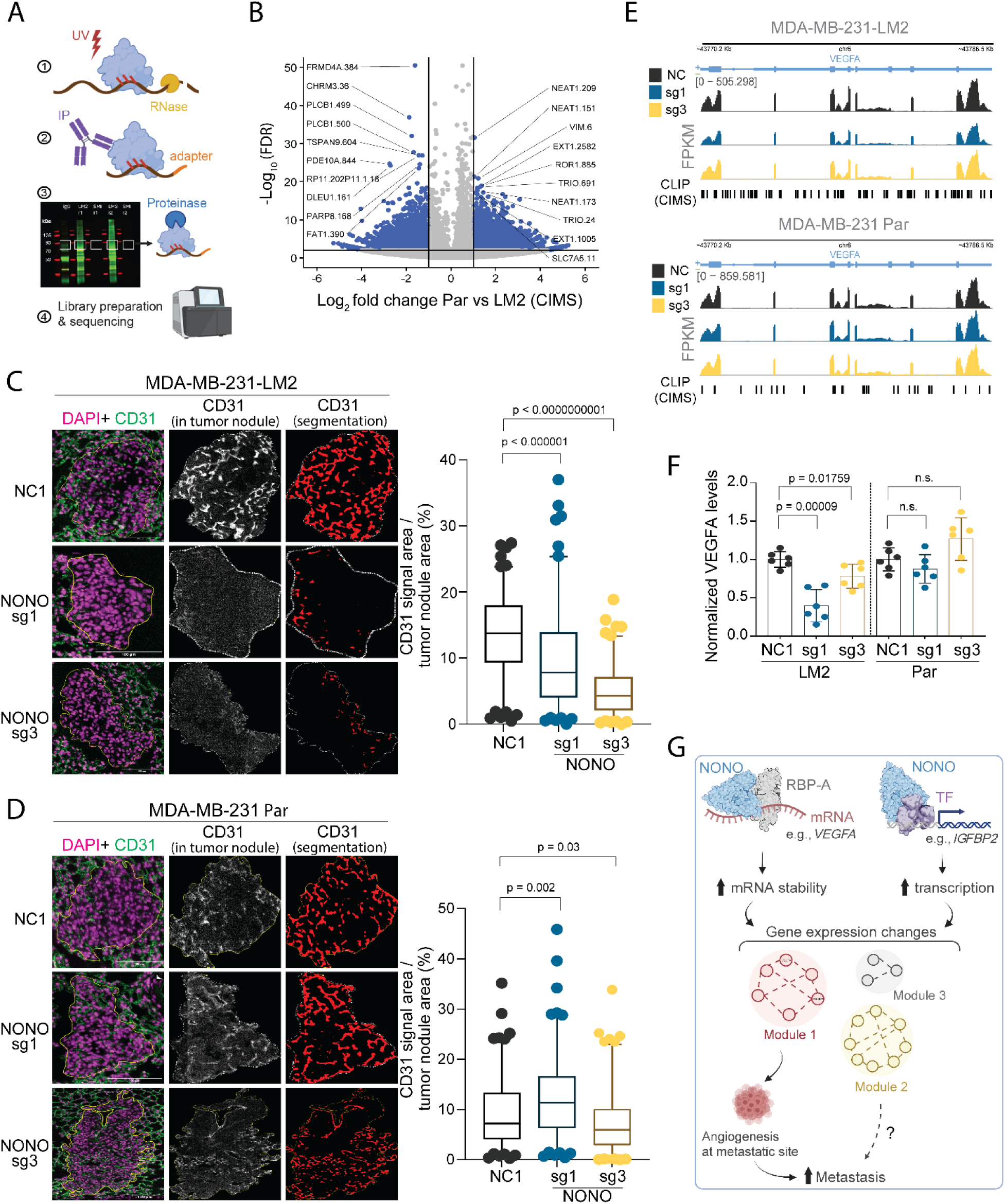
NONO regulates angiogenesis at the metastatic site of breast cancer cells with high metastatic potential. **(A)** Overview of experimental workflow of modified eCLIP: (1) 60 million cells were used for crosslinking at 254 nm to induce covalent bonds between RBPs and RNAs. (2) After lysis, DNase and RNase treatment, immunoprecipitation (IP) against NONO was performed and the bound RNA of the RBP-RNA complex was processed on-bead using enzymatic reactions to ligate an adapter and fluorescent dye, including multiple wash steps (see methods for details). Size-matched inputs (SMI) were processed in a similar way. (3) Processed RBP-RNA complexes were run on a gel and transferred to a nitrocellulose membrane. Regions containing RBP-RNA complexes were isolated and used for Proteinase K digestion. (4) RNA was isolated and used for library preparation and sequencing. **(B)** Volcano plot showing the log2 fold changes between the crosslinked-induced mutation (CIMS) signal in MDA-MB-231 parental (Par) and LM2 cells, and their corresponding false discovery rates (FDR). Highlighted in blue are CIMS peaks with a log2 fold change > 1 or log2 fold change < -1, and an FDR < 0.01. **(C, D)** (Left) Representative images of the indirect immunofluorescence (IF) anti-CD31 staining of lung tissues with metastatic nodules formed by MDA-MB-231-LM2 cells (C) or MDA-MB-231 parental cells (D) with NONO depletion (sg1 and sg3) and no depletion (NC1). The middle columns show the anti-CD31 staining alone just in the tumor nodule (the surrounding lung tissue was cleared out). The right columns show the CD31 segmentation images obtained after using the pixel classifier function of ilastik. (Right) Quantification of CD31⁺ vascular area as a percentage of tumor-nodule area: box-and-whisker plots show the median (center line), 25^th^ -75^th^ percentiles (box) and 5^th^ -95^th^ percentiles (whiskers); points beyond the whiskers are individual outliers. N = 125 tumor nodules per condition (25 nodules per mouse x 5 mice per condition); Wilcoxon rank-sum test. The IF images have a 100 µm scale bar. **E)** Tracks showing the mRNA-seq signal (FPKM) and CLIP signal (CIMS) across the *VEGFA* gene in MDA-MB-231-LM2 and parental cells, in control (NC1) and NONO knockdown (KD) conditions (sg1 and sg3). Fold changes (adjusted p-values) for *VEGFA* in the mRNA-seq experiment were as follows comparing NONO KD vs control cells: LM2 – fold change of 0.677 (adj. p-value of 8.71E-04); parental cells – fold change of 1.026 (adj. p-value of 0.82). **(F)** Quantification of primary VEGFA isoform levels in western blots of conditioned media from MDA-MB-231-LM2 and parental cells, in control (NC1) and NONO-depleted conditions (sg1 and sg3). VEGFA signal was normalized to transferrin loading control and plotted relative to average of NC1 per experiment; three independent experiments performed in duplicates; unpaired Student’s t-test. Representative western blots are in related figure supplement 2D. **(G)** Model summarizing pro-metastatic functions of NONO in breast cancer cells. Consistent with current literature on NONO molecular functions (reviewed in Ronchetti et al., 2024), we propose that depending on NONO’s binding partners, it can either promote the stability of certain mRNAs, such as *VEGFA*, or promote the transcriptional activation of target genes, such as *IGFBP2.* A convergence of these activities would regulate the gene expression of specific gene sets (modules). Taken together, our data suggests that at least one such module would promote angiogenesis at the metastatic site. Other modules may also have pro-metastatic functions that are yet to be characterized. RBP – RNA-binding protein; TF – transcription factor.

### NONO promotes metastatic angiogenesis of breast cancer cells with high metastatic potential

To identify potential downstream NONO targets that could be functionally relevant to the higher metastatic potential of MDA-LM2 cells, we aimed to identify the transcripts that were both directly bound by NONO in eCLIP and exhibited expression changes in transcriptomic analyses of NONO-depleted cells. To this end, we performed mRNA-seq on the highly metastatic MDA-LM2 and the poorly metastatic MDA-Par cells expressing control or sgRNAs targeting NONO (Figure 4–figure supplement 1D-E; Supplementary table X8). We then overlapped the differentially expressed genes between the MDA-LM2 and MDA-Par cells upon NONO depletion with the differential eCLIP CIMS data between MDA-LM2 and parental cells. This allowed us to enrich for differential NONO binding to transcripts that may be of functional consequence. This approach highlighted ∼ 400 differentially expressed genes between NONO depleted cells in MDA-LM2 versus MDA-Par cells that also exhibited differential NONO binding by eCLIP (FDR <0.01; Figure 4–figure supplement 1F). Pathway analysis of these differentially expressed genes with differential NONO binding showed significant enrichment in KEGG pathways related to cancer (Figure 4–figure supplement 1G). A closer assessment of the differentially expressed genes with differential NONO binding enriched in the KEGG “Pathways in cancer” prompted us to investigate whether NONO may be exerting its effects on metastasis by modulating pro-metastatic phenotypes such as migration and invasion, proliferation under hypoxia and/or angiogenesis. We first tested the effects of NONO depletion on migration and invasion using *in vitro* in transwell chamber invasion assays. Our studies revealed that NONO depletion equally reduced invasion and migration in the highly metastatic MDA-LM2 and parental cells, even though, as previously described (Goodarzi et al. 2015), the MDA-LM2 cells exhibit a higher baseline invasive capacity relative to the parental cells (Figure 4–figure supplement 2A-B). We then monitored the proliferation of control and NONO-depleted cells under hypoxia (0.5% O2) but did not observe any differences in proliferation between the various conditions (Figure 4–figure supplement 2C). Lastly, we performed indirect immunofluorescence staining for the endothelial cell marker CD31 on lung tissue sections from our experimental metastasis assays and quantified blood vessel densities in metastatic lung nodules. Interestingly, we observed a marked and consistent reduction in blood vessel density in the metastatic tumor nodules formed by MDA-LM2 cells with NONO depletion (Figure 4C), but not in the metastatic tumor nodules formed by the MDA parental cells with NONO depletion (Figure 4D). These findings suggest that these highly metastatic breast cancer cells are dependent on NONO for enhanced metastatic angiogenesis at a distant organ, a key trait linked to efficient metastatic colonization (Png et al. 2011).

### NONO regulates the expression of pro-angiogenic factors in highly metastatic breast cancer cells

We next sought to determine how NONO may regulate angiogenesis in highly metastatic breast cancer cells. To do this, we investigated the differentially expressed genes that exhibited differential NONO CLIP binding that were highlighted by the KEGG pathway analysis and identified vascular endothelial growth factor A (*VEGFA*) as *VEGFA* mRNA levels were reduced upon NONO depletion in MDA-LM2 cells, but not MDA-Par cells (Supplementary table X8), and the *VEGFA* transcript exhibited a strikingly different crosslinking-induced mutation sites pattern suggestive of more NONO binding in the highly metastatic cells relative to poorly metastatic breast cancer cells (Figure 4E). As VEGFA mediates its pro-angiogenic effects upon secretion (Apte et al. 2019), we evaluated its abundance in the conditioned media of cells expressing or depleted of NONO (Figure 4F). We found that, consistent with the mRNA-seq findings, NONO depletion significantly reduced the levels of the main VEGFA isoform in MDA-LM2 cells, but not in the parental cells (Figure 4F; Figure 4–figure supplement 2D). In parallel, to determine if NONO has a broader effect on the expression of angiogenesis regulators, we analyzed the conditioned media from MDA-LM2 cells expressing or depleted of NONO using a commercial protein array measuring 55 proteins related to angiogenesis (Figure 4–figure supplement 3). This approach highlighted additional angiogenesis regulators, such as IGFBP2, as being dependent on NONO expression (Figure 4–figure supplement 3A-B). Notably, IGFBP2 was previously identified as a driver of metastatic angiogenesis and metastatic colonization (Png et al. 2011; Li et al. 2020). Interestingly, *IGFBP2* showed almost no mRNA expression in the MDA-Par cells in comparison to MDA-LM2 cells. However, in MDA-LM2 cells, *IGFBP2* mRNA levels decreased following NONO depletion (Supplementary Table X8), and had only a few NONO binding sites identified by eCLIP (Figure 4–figure supplement 3C-D), suggesting NONO regulates the expression of *IGFBP2* in MDA-LM2 cells but likely via an indirect mechanism. Taken together, our data suggests that NONO positively regulates the expression of multiple pro-angiogenic genes, such as *VEGFA* and *IGFBP2*, in highly metastatic breast cancer cells (Figure 4G).

## DISCUSSION

Our findings highlight the prognostic significance of RNA-binding protein-mediated post-transcriptional regulatory networks across multiple cancers. We constructed a catalogue of 1273 RBP gene modules using target genes either bound or regulated by 399 individual RBPs. By quantifying the perturbations of these modules in patient tumors, we captured an aspect of their transcriptomic states that is not easily accessible through single-gene analyses. We found that the dynamics of the modules, rather than RBP expression itself, improve prognostic ability, consistent with earlier studies (Santhanam et al. 2023). We identified several RBP-associated modules that were prognostic of patient outcomes including 246 modules prognostic in multiple cancer cohorts. Amongst these there are RBPs with known roles in tumor progression and metastasis as well as several RBPs whose role in specific cancers have not, to the best of our knowledge, reportedly characterized before. Our findings support a prominent role for post-transcriptional regulation in tumorigenesis and cancer progression. Further experimental characterization is required to identify the combinatorial regulatory effects of the RBPs and to determine if their regulation is cooperative or competitive.

Metastasis is the primary cause of cancer-associated death (Mani et al. 2024) and is often reflected in the overall survival analyses of cancer patients. By comparing isogenic human breast cancer cell lines, with low and high metastatic potential, we aimed to identify RBPs that may specifically regulate gene expression programs that confer and maintain the highly metastatic state in breast cancer. Indeed, our high coverage, experimental metastasis CRISPR/Cas9 screen targeting 59 RBPs (Figure 2C-D) highlighted NONO as such a candidate RBP (Figure 2D). Depleting NONO specifically reduced metastasis of the highly metastatic MDA-LM2 cells, but not the parental cell population with lower metastatic potential (Figure 3). The impact of NONO on metastasis was not due to alterations in cellular proliferation, growth under hypoxia, or invasion (Figure 3–figure supplement 1C-D; Figure 4–figure supplement 2A-C). Instead, our biochemical, molecular and immunohistochemical assays revealed that NONO promotes a pro-angiogenic gene expression program that drives angiogenesis of tumor nodules at the metastatic site (Figure 4; Figure 4–figure supplement 3). Our data suggest that NONO likely achieves its pro-angiogenic function in the highly metastatic cells by regulating the levels of secreted pro-angiogenic factors, such as VEGFA and IGFBP2, two critical drivers of angiogenesis and metastatic angiogenesis.

Mechanistically, NONO has been suggested to promote cell proliferation and colony formation in breast cancer cells, including in MDA-MB-231 cells (Iino et al. 2020; Kim et al. 2020; Shen et al. 2022; Li et al. 2025). While we have not tested the impact of NONO depletion on colony formation, we did not observe a consistent and notable difference in cell proliferation upon NONO depletion in any of the cell lines we tested (Figure 3–figure supplement 1C-D). We speculate that the discrepancy in proliferation potential in our NONO knockdown cells compared to previous reports may be due to previous studies using RNA interference (Iino et al. 2020; Kim et al. 2020) to achieve NONO depletion, combined with indirect assessments of cell viability, such as CCK-8 (Kim et al. 2020) and MTT metabolic assays (Iino et al. 2020). In contrast, we depleted NONO using CRISPR interference and either visually monitored cell proliferation in real time using the Incucyte system (Figure 3–figure supplement 1C-D) or counted cells manually (Figure 4–figure supplement 2C). However, consistent with previous reports (Kim et al. 2020; Lone et al. 2023; Li et al. 2025) we did observe a slight reduction in the migratory and invasive capacity of NONO-depleted cells (Figure 4–figure supplement 2A-B) using transwell invasion assays. However, as the reduction in invasion potential was observed in both LM2 and parental NONO-depleted cells, we concluded that it could not explain the *in vivo* metastasis phenotypes we had previously observed, nor the metastatic state-dependent effects of NONO.

NONO exhibits increased expression in many types of cancer, including breast cancer, when compared to normal tissues (Iino et al. 2020; Kim et al. 2020; Shen et al. 2022; Lone et al. 2023; Ronchetti et al. 2024). Our analysis of TCGA and METABRIC data corroborated previous findings suggesting that higher NONO levels associate with reduced overall survival (Figure 2E; Figure 2–figure supplement 2A). In an independent cohort of 127 Japanese breast cancer patients, high NONO expression as detected by IHC was also associated with significantly shorter distant disease-free and overall survival (Iino et al. 2020). We questioned whether the highly metastatic LM2 cells had higher NONO levels, which may perhaps account for the difference in the metastatic phenotype compared to the parental cell line. Interestingly, we did not observe a consistent increase in NONO levels in highly metastatic MDA-LM2 breast cancer cells (Figure 4–figure supplement 4). This was in line with a more granular analysis of the METABRIC data which did not highlight an association between NONO levels and patient survival in TNBC patients (Figure 2–figure supplement 2D) but did reveal an association of the NONO-controlled module with overall survival in TNBC (Figure 2–figure supplement 2F). Taken together, our experimental data and the prognostic module analyses point to a model in which the effects of NONO on TNBC metastasis may be more dependent on specific interactions with different binding partners leading to distinct RNA targets in individual cancers, rather than simply being driven by increased NONO protein expression (Figure 4G). This also highlights the prognostic utility of the RBP-controlled gene expression modules.

Lastly, our data suggests that NONO can regulate the levels of pro-angiogenic factors in certain TNBCs with high metastatic potential (Figure 4; Figure 4–figure supplement 3). *VEGFA* and *IGFBP2* appear to be potential NONO effectors mediating this phenotype. In line with these findings, one of the computationally defined NONO modules predictive of overall survival in breast cancer (Figure 2F; Figure 2–figure supplement 2B) contains *VEGFA* (Supplementary Table X0), independently validating it as a relevant NONO target. It is unclear from our data whether NONO promotes transcription, stability, or both transcription and stability for *VEGFA* and *IGFBP2*. As there are previous reports of NONO mediating transcript stability (Lu and Sewer 2015; Ding et al. 2020; Li et al. 2023), it is possible that NONO helps stabilize the *VEGFA* transcripts specifically in the MDA-LM2 cells, given the substantially higher density of CLIP peaks on the *VEGFA* mRNA we recovered in the MDA-LM2 cells compared to the parental cells (Figure 4C). However, the low number of NONO CLIP peaks on the *IGFBP2* mRNA in the MDA-LM2 cells, combined with the significant decrease in IGFBP2 levels following NONO KD (Figure 4–figure supplement 3) hint at potential transcriptional regulation of *IGFBP2* by NONO or an indirect downstream regulatory effect. Further studies are needed to more exhaustively define the molecular details underlying the regulation of pro-angiogenic gene expression programs by NONO in highly metastatic breast cancer cells.

Although therapeutically targeting RBPs is challenging due to their complex interactions and lack of traditional binding pockets (Kathman et al. 2023; Jungfleisch and Gebauer 2025), a stereoselective, small molecule NONO ligand, (R)-SKBG-1, has recently been developed (Kathman et al. 2023). (R)-SKBG-1 treatment inhibited the transcription of oncogenic mRNAs in prostate and breast cancer cells but also appeared to induce considerable NONO-independent changes in the transcriptome (Kathman et al. 2023). Current efforts to improve the specificity of NONO ligands (Lindsey et al. 2026) may result in more selective inhibition of NONO, enabling a better understanding of its pleiotropic functions across various disease contexts, and potentially providing a foundation for therapeutic development.

Our findings implicate NONO in the progression of breast cancer metastasis and reveal its importance specifically in highly metastatic human breast cancer cells, suggesting that NONO may serve as a promising therapeutic target to address breast cancer cells likely to metastasize, with potentially reduced toxicities to other cells that are not as dependent on NONO’s functions. Continued search for such metastatic state-dependent regulators may uncover additional critical drivers of cancer progression whose targeting may have enhanced clinical utility and safety.

## Methods

### Data sources and pre-processing

Analyses were carried out using the R statistical computing environment (R Core Team, 2013) (versions 3.2.3, 3.6.3). We used cancer cohorts analyzed through The Cancer Genome Atlas (TCGA) with molecular and clinical data obtained from Broad Institute’s Genome Data Analysis Center and from Liu et al. (Broad Institute TCGA Genome Data Analysis Center, 2016; (Liu et al. 2018)). Sample-scaled quantile-normalized gene-level RNA sequencing data were used for tumor-normal comparisons. Expression levels of genes were compared in primary tumor samples and tumor-adjacent normal samples using a Mann-Whitney test followed by multiple hypothesis correction. Genes with FDR < 0.01 and |log-ratio| > 1.25 were considered to be differentially expressed. Gene-level data were used for transcriptome analyses. We defined differentially expressed proteins in a similar manner (Wang et al. 2023). Additionally, we obtained clinical metadata and transcriptomic data from the METABRIC consortium (Curtis et al. 2012; Pereira et al. 2016; Rueda et al. 2019). Transcriptomic data (log intensity levels) from the Illumina HT-12 v3 microarray platform was used for all downstream analyses.

### RBP associated gene modules

RBP associated modules were defined both based on loss of function perturbation experiments of RBPs in cell lines and based on bound targets of RBPs. For RBP modules based on loss-of-function perturbations we included separately positively and negatively regulated targets of RBPs. These were defined using transcriptomic analyses upon RBP loss-of-function perturbations from the ENCODE collection. Both CRISPR- as well shRNA-based RBP perturbations were used to define RBP transcriptional modules. For each perturbation, differential expression analyses were carried out between experiments in which an RBP was perturbed and control experiments (Experiment target field set to “Non-specific target control”) using a t-test on the log-normalized counts. After multiple hypothesis correction, negatively regulated (positively regulated) RBP targets were defined as genes with fdr < 0.05 and log-fold change > 0 (< 0). For RBP-associated modules of bound gene targets, modules were defined based on eCLIP experiments from the ENCODE project (Van Nostrand et al. 2020; Kagda et al. 2025). RBP-bound regions were downloaded as “bed narrowPeak” files from cell-lines mapped to GrCh38 human genome. Genes whose UTRs (maximum size 5kb) showed overlaps with peaks in 50% or more of the eCLIP experiments were considered to be bound by the RBP. TF-bound targets were defined as genes whose promoter regions (maximum size 5kb) overlapped with peaks in 50% or more of the ChIP-seq experiments. Overlaps were identified using the GenomicRanges R packages (Lawrence et al. 2013).

### Minimizing redundancies between modules

We identified the extent of redundancy between individual RBP associated modules as described previously (Santhanam et al. 2023). To reduce redundancy of recurrently prognostic RBP associated modules, we applied Affinity Propagation (R package ‘apcluster’) (Frey and Dueck 2007) on the matrix of similarity measures of all module pairs. For OVS, we identified 28 exemplar modules through Affinity propagation, which were used to represent modules in that cluster. We visualized 12 module exemplars for positively-regulated or bound RBP targets and 16 exemplars for negatively-regulated RBP targets.

### Module Perturbation Scores

Module perturbation scores (MPS) were calculated as described previously (Santhanam et al. 2023). MPS indicate the module’s perturbed activity in an individual patient transcriptome within a cancer cohort. Patients with significant module activation (repression) correspond to transcriptomes in which genes in the module are relatively up-regulated (down-regulated) and labelled MPS^+^ (MPS^−^). A module with a positive MPS score (MPS^+^) in a patient (labeled significant module activation), corresponds to relative up-regulation of genes in the module in that patient transcriptome. Likewise, a module with a negative MPS scores (MPS^−^) in a patient (labeled significant module repression), corresponds to relative down-regulation of genes in the module in that patient transcriptome.

### Patient stratification and survival analyses

As described previously (Santhanam et al. 2023), for patient stratification, module perturbation scores were sorted and survival differences were quantified between patients with significantly activated (MPS+) and significantly repressed (MPS–) module perturbation scores using the ‘survival’ package in R (https://github.com/kassambara/survminer). The number of patients used in the MPS+ and MPS– groups were determined based on the size of the cohort (n = 25, 50, 100, 250, 400, 500). Additionally, for every module we also compared survival differences between all patients labeled MPS+ and MPS–. All survival comparisons were performed for overall survival. We obtained the log-rank test p-values, Cox proportional hazards model p-values, their associated z-scores from Wald test and hazard ratios (HR). Survival curves were visualized by using the ‘survminer’ R package version 0.4.8. For visualization, survival curves were truncated when less 5% of at risk patients remained when specified.

### Identifying prognostic RBP associated modules

The module perturbation scores for all modules in our catalog were computed as described above for each patient transcriptome sample. Samples were ranked by absolute non-zero MPS in both MPS activated (MPS > 0) and repressed groups (MPS < 0) to define MPS+ and MPS– sample groups. We chose a fixed number of samples from each group (as specified above) and quantified the survival differences between them. We defined a module to be prognostic in a given cohort when survival differences were significant (log-ratio rank test FDR < 0.01, Cox proportional hazard p-value < 0.05).

### Biological processes enriched in modules

We carried out Gene Ontology enrichment analyses to identify processes underlying genes comprising each module to provide additional functional context (R package ‘clusterProfiler’ v14.4.6; Yu et al. 2012a) in R version 4.4.1.

### Shiny app

We designed a shiny application to enable clinical significance assessments of groups of genes. We utilize our MPS framework to estimate the direction and amplitude of how a gene module changes in individual patients with a cancer cohort and then identify how these perturbations are associated with prognosis in that cohort. We provide survival stratification of patients based on these module perturbation scores and also provide sub-stratification of patients based on commonly used histopathological parameters (Santhanam et al. 2023). The app was written in R version 4.4.1 and shiny version 1.12.1 with the input to the app being a searchable set of RBP modules (pre-existing modules) or a user-provided .txt file that contains gene symbols (one per line). The app is deployed on Posit Connect Cloud server with the data hosted on a GCS bucket.

The interactive application was developed using the R Shiny framework, employing a decoupled architecture to isolate data-intensive operations from the user interface. Environment reproducibility was ensured via a manifest.json dependency tree, facilitating consistent deployment on Posit Connect with packages sourced from CRAN and Bioconductor. To optimize performance and to minimize memory requirements, we utilized a “on-demand” data retrieval strategy for cloud storage. The server logic file (app.R) executes the reactive framework to surface user inputs into dynamic survival analyses and visualizations. The app provides the option to the user to search for RBPs based on RBP gene symbols or upload a .txt file to define a gene set (one gene symbol per line).

### Tissue culture

MDA-MB-231 cells (ATCC and MDA-MB-231-LM2 cells (highly metastatic derivative of MDA-MB-231 previously generated by two rounds of in vivo selection in the lungs of NSG mice and obtained from J. Massague of MSKCC; Minn et al. 2005), MDA-MB-468 cells (gift from S. Chandarlapaty, Human Oncology & Pathogenesis Program, Memorial Sloan-Kettering Cancer Center, USA) and HEK293T cells (ATCC) were cultured in DMEM (Gibco, 11995-065) supplemented with FBS (f.c. 10% v/v; Sigma-Aldrich, F2442) and GlutaMAX™ supplement (f.c. 1% v/v; Gibco, 35050061). MDA-MB-231, MDA-MB-231-LM2 (Minn et al. 2005) and MDA-MB-468 cells (Furlow et al. 2015) stably express a triple reporter including firefly luciferase for bioluminescent imaging (Ponomarev et al. 2004). All cells were cultured at 37 °C and 5 % CO_2_ and split every 2-4 days depending on their confluence. The passage number was less than 20 for all cells used in experiments. Cultured cells were tested for mycoplasma on a quarterly basis using the Universal Mycoplasma Detection Kit (ATCC, 30-1012K) or e-Myco PLUS Mycoplasma PCR Detection Kit (Bulldog-Bio, 2523348).

For experiments where conditioned media was collected: the cells were plated the evening before to reach ∼90% confluence in 10 cm^2^ dishes the next morning. The next morning, the cells were washed twice with 10 mL of 1x DBPS, then incubated with 6 mL of pre-warmed DMEM (Gibco, 11995-065) for 6.5 hours. The conditioned media was collected, spun down 5 min at 1000g to remove cell debris, then 5.5 mL of media were concentrated using Amicon® Ultra Centrifugal Filter, 10 kDa MWCO concentrators (Milipore, cat.# UFC901024) (50-55 min spin at 4000g, 4C). The conditioned media was either used for Western blot analyses for VEGFA (1:1000, #50661S Cell Signaling Technologies) or transferrin (1:1000, #ab82411 abcam), or used for detection of angiogenesis-related proteins using the Proteome Profiler Human Angiogenesis Array Kit (R&D Systems, cat.# ARY007) following the manufacturer’s instructions (the quantification was done using the Fiji/ImageJ software, v.1.54p; Schindelin et al. 2012).

### CRISPR/Cas9 in vivo screen using a pan-RBP sgRNA library

A custom “pan-RBP” CRISPR/Cas9 guide library was designed to contain 8 guides per gene to target the coding region of 1536 human RNA binding proteins (RBPs) (Gerstberger et al. 2014) and manually curated ribonuclease genes, for a total of 12,288 sgRNAs. The top ranked guide RNAs that targeted their Pfam conserved domains were selected using CRISPick (Doench et al. 2016; Sanson et al. 2018). Any guide RNAs that targeted more than one gene were discarded and additional top ranked guides that targeted non-conserved domains of RBPs and ribonucleases were supplemented so that every gene had 8 guide RNAs. For efficient transcription of guide RNAs using the U6 promoter, the first nucleotide of all guide RNAs started with a “G”. Oligonucleotides for sgRNAs were synthesized by CustomArray and sgRNA libraries were cloned as previously described (Wang et al. 2014; Wang et al. 2017). The sgRNAs were cloned into pLentiv2-opti vector, a gift from Dr. Kivanc Birsoy.

Lentiviral production was conducted according to protocol (Joung et al. 2017) and MDA-MB-231 cells were spinfected at viral MOI of 0.6. After 24 hours, cells were selected using 0.25 ug/mL puromycin. After 24h from the completion of antibiotic selection, 1 million cells were injected bilaterally into the mammary fat pads of 8 NSG mice, for a total of ∼16 million cells being injected in vivo, achieving >1000x coverage of the library across all the mice. In parallel, an initial timepoint cell pellet (>1000x coverage) was frozen down. Tumor progression was monitored weekly at primary and metastatic sites. Mice were sacrificed 70 days post injection and bilateral primary tumors were harvested, as were metastatic lung nodules.

Genomic DNA from the initial timepoint cell pellet, and from the tumors and lung nodules was isolated using Qiagen DNeasy Blood & Tissue Kit, and the guide region of was amplified using a TaKaRa PCR protocol and uniquely barcoded primers from each sample (proprietary, gift from Dr. Kivanc Birsoy). Samples were quantified, pooled, and then sequenced using Illumina NextSeq 75SR.

### Analysis of pan-RBP CRISPR/Cas9 in vivo screen

Difference of median guide abundances targeting genes between the final (post-primary tumor formation) compared to the initial abundance was computed. For a given gene, the median score of all guides targeting it was defined to be the CRISPR score for that gene. We used a CRISPR score cut-off of 1 to identify RBPs whose perturbation had significant impact on primary tumor formation.

### Secondary in vivo experimental metastasis screen

We cloned a small sgRNA library of 388 guides targeting 59 RBPs (6 sgRNAs per gene, except for RMBY1J, which was targeted by 4 sgRNAs) into the lentiCRISPRv2 (Addgene # 52961) backbone using established protocols (Joung et al. 2017). The guide RNA sequences were selected from the established sgRNA libraries TKOv3 (Mair et al. 2019 addgene #90294) and Brunello (Doench et al. 2016 addgene # 73179). The custom library also included 18 sgRNAs targeting “safe” genomic regions selected from the Bassik lab library (Morgens et al. 2017 ; https://www.addgene.org/pooled-library/bassik-human-crispr-knockout/) and 18 non-targeting sgRNAs selected from the Brunello library. Note that due to an error, the sgRNAs against *TENT4A* ended up being guides targeting *POLK*. The correct targeted gene is noted in Supplementary Table X6. The small custom sgRNA library was then used to generate lentiviral particles and transduced into MDA-MB-231 and MDA-LM2 cells carrying a luciferase reporter according to established protocols, at low MOI of 0.3-0.4 per cell line (Joung et al. 2017). Following selection of the transduced cells with 2 ug/mL puromycin, the cells were expanded until a week passed from the initial transduction to maximize Cas9 editing. Subsequently, the cells were either frozen down as initial timepoint samples (T0, ∼2000X coverage per sample in duplicates), or injected into NSG mice via tail vein at 400,000 cells per mouse in 100 uL of 1xPBS, with 6 mice per cell line. The lung colonization by the breast cancer cells was monitored using the IVIS system immediately after injection. For the MDA-LM2 cell line, 6/6 mice had detectable bioluminescent signals, while 4/6 mice had detectable bioluminescent signal for the MDA-MB-231 cells.

The mice were observed for any signs of distress during the experiment, and the growth of the lung metastases was monitored using IVIS. The lungs were retrieved when bioluminescent signals neared saturation (> 1x E^9 total Flux [p/s]) to enrich for tumor cells in the lung tissue. The lungs were first perfused with cold 1x PBS, then minced on ice with a scalpel and resuspended in 2mL of HBSS2+ buffer (HBSS with calcium and magnesium (Gibco, 24020) supplemented with 2% FBS, 1 mM sodium pyruvate (Gibco, 11360), 25 mM HEPES (Gibco, 15630), 2 mg/mL collagenase IV (Worthington, LS004188), and 0.1 mg/ml DNAse I (Roche, 10104159001)), followed by incubation for 1 hour at 37 °C on an orbital shaker at 80 rpm. After the incubation, 7 mL of HBSS2− buffer (HBSS without calcium and magnesium (Gibco, 14170), 2% FBS, 1 mM sodium pyruvate and 25 mM HEPES) were added to the digested tissue, and the tissue was further homogenized with a serological pipette. The mixture was then mashed through a 70 µm strainer and centrifuged at 500g for 5 min at 4°C. Next, the supernatant was aspirated, the pelleted cells were incubated in ACK lysis buffer (Lonza, 10-548E) for 3 minutes at RT, and then the mixture was neutralized with HBSS2− and centrifuged again. The supernatant was aspirated, the cells resuspended in 500 uL of HBSS2- buffer and counted using a hemocytometer. The human tumor cells from the mixture were then enriched using the Mouse Cell Depletion Kit (Miltenyi Biotec, Inc. # 130-104-694) following the manufacturer’s instructions, managing to retrieve enough cancer cells to reach > 800x library coverage per mouse.

The genomic DNA was extracted from the tumor cells using the Quick-DNA Midiprep Plus Kit (Zymo Research, #D4075), and the NGS libraries generated using the NEBNext® Ultra™ II Q5® Master Mix (NEB, #M0544L) following established protocols (Joung et al. 2017). The NGS libraries were sequenced using a MiSeq system (Illumina), 1 x 80 cycles, generating enough reads for > 1000x library coverage per sample. The raw sgRNA counts were analyzed using the mageck mle function from the MAGeCKFlute package (Wang et al. 2019), using the “safe” controls in the library for normalization. The analysis produced a beta-score indicative of the enrichment (if positive) or depletion (if negative) of the sgRNAs targeting a specific gene in the lung metastases compared to the T0 samples.

### Protein extraction

8x10^5^ to 2x10^6^ cells were harvested by trypsinization and lysed by adding 10 µl RIPA buffer (G-Biosciences, 786-490) with protease inhibitor (f.c. 1x; Thermo Scientific, 87785) per 1x10^5^ cells and vortexing for 20 seconds at maximum speed, followed by an incubation on ice for 15-30 minutes with occasional vortexing. Cell debris was removed by centrifuging at 13,000 rpm at 4 °C for 10 minutes and transferring the supernatant to a fresh tube. The protein content was quantified using the BCA kit (Thermo Scientific, PI23225) and spectrophotometer (Thermo Scientific, Nanodrop 1000).

### SDS-PAGE

The final protein concentration of each lysate was adjusted to the concentration of the sample with the lowest concentration by adding RIPA buffer. Loading buffer (f.c. 1x; Invitrogen, NP0008) and reducing agent (f.c. 1x; Invitrogen, NP0009) were added, the samples were vortexed, boiled for 5 minutes at 95 °C, cooled down on ice and briefly centrifuged in a tabletop centrifuge. At this optional stopping point, samples were stored at -20 °C. A protein ladder (Li-Cor, 928-60000) and equal amounts of 10-25 µg protein per sample were loaded on a 1.5 mm 4-12% Bis-Tris gel (Invitrogen, NP0335BOX). The gel was run in a gel electrophoresis chamber filled with MOPS running buffer (f.c. 1x; Invitrogen, NP0001) with antioxidant (f.c. 0.2% v/v; Invitrogen, NP0005) at 150 V for 90 minutes at RT or at 180 V for 60 minutes on ice.

### Western Blot

Proteins were transferred in transfer buffer (Biorad, 10026938) from the gel to a PVDF membrane (Merck, IPVH00010) activated in ethanol for at least one minute using the Trans-Blot Turbo Transfer System (Biorad, 1704150). The transfer was run twice for 7 minutes at 2.5 A for 2 gels or 1.3 A for 1 gel. The membrane was blocked in PBS blocking buffer (Li-Cor, 927-70001) for 30-60 minutes at RT while shaking. The membrane was incubated with primary antibody diluted in PBS blocking buffer with Tween20 (f.c. 0.2% v/v; Sigma-Aldrich, P2287) and sodium azide (f.c. 0.04% v/v; G-Biosciences, 786-299) overnight at 4 °C while shaking or at RT for two hours while shaking. Primary antibodies used were rabbit anti-NONO (1:1000, Proteintech, 11058-1-AP) and mouse anti-HSC70 (1:10000, Santa Cruz Biotech, sc-7298). The membrane was washed four times for five minutes in PBS-T (0.2% v/v tween in 1x PBS) while shaking at RT. The membrane was incubated with HPRT-coupled secondary antibody diluted in TBS-T (0.2% tween in 1x TBS) with BSA (f.c. 5% w/v; Bio-Rad, 1706404) for 30 minutes at RT while shaking. Secondary HRP-coupled antibodies used were sheep-anti mouse (1:4000, Cytiva, NA931-1ML) and goat anti-rabbit (1:3000, Invitrogen, 65-6120). After three washing steps with TBS-T for 10 minutes at RT while shaking, the membrane was washed in TBS for 5 minutes at RT while shaking. The membrane was developed using the ECL-1 reagent mix (Thermo Scientific, 32106) and films (Fujifilm Corporation, 47410 19291) on a film developer (Konika Minolta, SRX-101A) or the Chemidoc MP Imaging System (Biorad, 12003154).

### CRISPR interference to generate NONO KD cells

Single guide RNAs (sgRNAs; IDT, non-targeting sgRNA 1 (NC1): GCGTACGACAATACGCGCGA; human NONO sgRNA 1 (hNONO sg1): GCTGGTATCTCCTCGGAGTAA; hNONO sg2: GTACTCCGAGGAGATACCAGT; hNONO sg3: GTCTACCGACTGGTATCTCCT) were cloned into the pXPR_050 plasmid (Addgene, #96925). A third-generation lentiviral system was used to express the resulting plasmids containing sgRNAs and the pHR-UCOE-SFFV-Zim3-dCas9-P2A-Hygro plasmid (Addgene, #188768) in the MDA-MB-231 and MDA-MB-231-LM2 cell lines. NONO depletion was validated by Western Blot.

### Transfection and lentiviral transduction

60-70 % confluent 293T cells were transfected with 1.5 µg pRSV-Rev (Addgene, 12253), 1.5 µg pMDLg/pRRE (Addgene, 12251), 3 µg pMD2.G (Addgene, 12259) and 10 µg pHR-UCOE-SFFV-Zim3-dCas9-P2A-Hygro (Addgene, 188768) or 10 µg pXPR_050 plasmid cloned to include the sgRNA sequence using Lipofectamine 2000 (f.c. 4 µl/µg of DNA; Invitrogen, 11668030).The medium was changed to fresh DMEM (Gibco, 11995-065) with FBS (f.c. 10% v/v; Sigma-Aldrich, F2442) and GlutaMAX™ supplement (f.c. 1% v/v; Gibco, 35050061) after 12-14 hours. 48 hours after transfection, the supernatant of 293T cells was collected and filtered through a 0.45 µm filter (Pall Corporation, 4614) for transduction of the target cells. The target cells were split to a confluence of around 50%, polybrene (f.c. 8 µg/ml) and viral supernatant in a volume equal to the volume of media in which cells were resuspended were added to the lifted cells. A transduction control plate receiving no viral supernatant was included. The next day, media were changed to DMEM (10% FBS, 1% GlutaMAX) containing hygromycin for selection of cells containing the Zim3dCas9 plasmid after the first transduction or puromycin to select for cells containing the pXPR_050 sgRNA plasmid after the second transduction of MDA-LM2 or parental MDA-MB-231 cells. Transduced cells were selected in puromycin (f.c. 2 µg/ml) for 3-5 days or hygromycin (f.c. 500 µg/ml) for 5-7 days, until all cells on the transduction control plate were dead. After selection, the MDA-MB-231-CRISPRi and MDA-LM2-CRISPRi cells were cultured in media additionally supplemented with puromycin (f.c. 0.5 µg/ml; Gibco, A11138-03) and hygromycin (f.c. 250 µg/ml; Gibco, 10687010). MDA-MB-231-Zim3dCas9 and MDA-LM2-Zim3dCas9 cells were cultured in media additionally supplemented with hygromycin (f.c. 250 µg/ml).

### Animal Ethics Statement

All animal experiments adhered to principles outlined in the Guide for the Care and Use of Laboratory Animals (8^th^ edition, 2011, National Academy of Sciences) and complied with ARRIVE guidelines. All animal experiments were approved by the Institutional Animal Care and Use Committee (IACUC) at The Rockefeller University.

### In vivo lung metastasis assays

NOD.Cg-*Prkdc^scid^ Il2rg^tm1Wjl^*/SzJ (NSG; The Jackson Laboratory, 005557) mice were housed in a specific pathogen free (SPF) facility and at ambient temperature in 12-hour light/dark cycles with unlimited access to food and water.

50,000 NONO sg1, NONO sg2, NONO sg3 or NC1 MDA-LM2 cells or 50,000 NONO sg1, NONO sg3 or NC1 parental MDA-MB-231 cells were injected into 5 female age-matched, 8–10-week-old NSG mice (The Jackson Laboratory, 005557) per group by tail vein injection. No statistical methods were used to estimate the sample sizes; sample sizes were determined based on experience from previous experiments. The cells were prepared by trypsinization, counting the number of live cells of 8-24 µm size as an average of 7 fields of view twice for each cell line using an automated cell counter (Corning, 6749), transferring the necessary volume into a Falcon tube, centrifuging at 230 g for 10 min at 4 °C, washing the pellet with 5 ml PBS, resuspending the cells in 1 ml PBS and transferring them through a 70 µm restrainer into a cryogenic vial.

Bioluminescent signal over the lungs was measured on the day of injection and subsequently every 3-7 days by anesthetizing the mice with isoflurane (Dechra, ISO250) using the XGI-8 anesthesia system (Caliper Life Sciences; adjusted to 2.5 % isoflurane and 1 l/min), injecting 100 µl luciferin (f.c. 15 mg/ml; Gold Biotechnology, 115144-35-9) retroorbitally and measuring lung photon flux 3-5 minutes after injection using the IVIS Lumina II (Caliper) or IVIS Spectrum (Caliper) with an exposure time of one minute. Mice were ear-punched to identify individual mice and to be able measure them in the same order. The lung photon flux was normalized to the lung photon flux on the day of injection. Once one mouse reached the endpoint, defined as a lung photon flux fold change of at least 100 or severe signs of distress, such as hunching, unkept fur or weight loss, all mice were euthanized by cervical dislocation. Mouse lungs were perfused with 10 ml PBS, retrieved and fixed in 5 ml PFA (f.c. 4% in PBS) for at least 24 hours. Lungs were washed in PBS for 20 minutes at RT and prepared by a dehydration series of washing in 70 % ethanol (in PBS), 80 % ethanol, and 100 % ethanol for each 30 minutes at RT while shaking. Organs were stored in 70 % ethanol at 4 °C and sent for histology to Histoserv (Histoserv, Inc., 19265 Amaranth Drive, Germantown, MD 28047, USA). Generated H&E stain slide scans were analyzed using the QuPath software (Bankhead et al. 2017 ;RRID:SCR_018257). Metastatic nodules were defined as ≥ 30 cancer cells and annotated manually. Histological analysis was performed in a blinded manner.

### In vivo bone metastasis assay

50, 000 MDA-MB-468 cells per mouse were injected into the caudal artery of 5 NSG mice per condition (NC1, NONO sg1 and NONO sg3). Bone photon flux was quantified on the day of injection, 7 days after injection and subsequently every 3-5 days using the retroorbital luciferin injections and the IVIS system as explained above, with the difference that the region of interest was set to the femurs. Endpoint definitions were the same as explained above. One mouse in the NONO sg1 group died two days after injection and was excluded from the analysis. Bones were harvested and fixed in 4% PFA at 4 °C for 24 hours. Decalcification was performed in 0.5M EDTA (Teknova, E0308) on a shaker at 4 °C for 1-2 weeks. EDTA was changed every 2-4 days. Decalcified bones were stored in 70% ethanol and sent to Histowiz, Inc. (30-02 48th Ave, Suite 110, Long Island City, NY 11101) for processing and scanning of H&E sections.

### RNA sequencing

Cells were grown in triplicates per experimental condition at a confluence of around 30% on a 10 cm^2^ dish and were harvested by scraping on ice in 1 ml PBS after aspirating the media and centrifuging at 5867 g for 80 seconds at 4 °C. RNA was isolated using the Total RNA Purification Kit (Norgen Biotek, 37500) with addition of ß-Mercaptoethanol (Gibco, 21985023) to RLT buffer and included RNase-free DNase I (Norgen Biotek, 25720) treatment. RNA quality was controlled on a spectrophotometer (DeNovix, DS-11FX+) and on the Agilent 2100 Bioanalyzer. Quality control criteria for RNA included a 260/280 ratio of ∼ 2, 260/230 ratio ≥ 2 and RIN ≥ 9.

RNA sequencing libraries were prepared in triplicates per experimental condition using the TruSeq RNA Library Prep kit (Illumina, RS-122-2002). Individual library fragment sizes were assessed using Tapestation (Agilent). Individual library concentrations were measured using the QUBIT HS dsDNA kit (Invitrogen, Q32854). Libraries were pooled at 10 nM in TrisHCl pH 8.5 (Teknova, T5085). The pooled library was submitted for sequencing on the NovaSeq SP flowcell (38 mio. reads per sample, 2x150 bp).

### RNAseq analysis

We generated counts matrices from the raw fastqs by pseudoalignment against hg38 using salmon (Patro et al. 2017) and loaded the resulting tables into R with tximport (Soneson et al. 2015). Samples were normalized and variance-stabilized and differentially expressed genes were called through the limma-voom (Law et al. 2014) pipeline. For volcano plot visualizations, we selected empirical thresholds of p-value < 0.05 and log-2 fold change > 0.2.

### In vitro cell proliferation assay

4.000 cells per well were seeded onto a 96 well plate in six replicates per experimental condition. Cells were allowed to attach for 30 minutes at RT and were incubated at 37 °C and 5 % CO_2_ in culture medium. Cell confluence was measured every 6h using the Incucyte S3 imaging system (Sartorius).

### Hypoxia assay

100.000 NC1, NONO sg1 and NONO sg3 MDA-MB-231 Par and MDA-MB-231-LM2 cells were seeded in three replicates and cultured in a hypoxia chamber with 0.5% O_2_ for 24, 48 and 72 hours. Numbers of live cells were counted twice per replicate, using a Neubauer counting chamber and trypan blue for exclusion of dead cells.

### Transwell invasion assay

Cells were split to a confluence of around 20-30% and were allowed to attach for 12h in culture medium (DMEM (Gibco, 11995-065) with FBS (f.c. 10%; Sigma-Aldrich, F2442); D10F). Cells were starved for 17 hours in starvation medium (DMEM (Gibco, 11995-065) with FBS (f.c. 0.5%; Sigma-Aldrich, F2442); D0.5F). Matrigel-coated transwell inserts (Corning, 354483) were rehydrated in D0.5F for 2 hours at 37 °C. 750 µl freshly prepared D10F was transferred to the bottom of a well of a 20-well plate. Starved cells were trypsinized and 50.000 cells per well were seeded in 500 µl D0.5F on top of the transwells inserted above the D10F medium in triplicates per experimental condition. Cells were incubated on transwell inserts at 37 °C and 5% CO_2_ for 24 hours. Inserts were rinsed briefly in PBS and top cells were scraped off using cotton swabs. Cells were fixed on inserts in 4% PFA for 15 minutes followed by washing three times for 5 minutes in PBS while shaking at RT. Inserts were cut out and mounted using 2 drops of DAPI mounting medium (Invitrogen, P36941). Slides were imaged using a fluorescent microscope (Revolve Microscope, Echo) at 10X magnification and 30-40 % brightness in the DAPI channel. 11 representative regions per transwell were analyzed. Regions on an outer rim were found to contain more cells than the rest of the inserts, in contrast to an inner rim with almost no cells. These rim regions were not imaged. Invaded cells were counted manually in a blinded manner.

### Modified eCLIP

We used the CLIP-seq protocol described by Karner et al. (Karner et al. 2026). In analogy to the eCLIP method (Van Nostrand et al. 2016), we included a second dephosphorylation step and size-matched input controls (SMI) for each cell line (MDA-LM2 and MDA-Par). The protocol described by Karner et al. (2026) was followed with these modifications:

### Lysis

We used 6 -15cm2 plates, around 90 million cells, per sample for crosslinking. Cell pellets were lysed in 1.8 ml Low Salt Wash buffer with added RNAse inhibitor (Thermo Scientific, AM2694; f.c. 0.2U/ul) and protease and phosphatase inhibitor (Thermo Scientific, 78447; f.c. 1X). DNAse and RNAse treatments were performed as described by Karner et al. (2026).

### Immunoprecipitation

75 µl Protein A Dynabeads™ (Invitrogen, 10001D) were washed twice in PBST (f.c. 0.02% Tween 20) and pre-conjugated by end-over-end rotating with 9 µg of NONO antibody (Proteintech, 11058-1-AP) or 9 µg of Rabbit IgG Control antibody (Proteintech, 30000-0-AP) for 90 minutes at RT. Pre-conjugated beads were washed twice in PBST, once in low salt wash buffer, and were resuspended in 600 µl low salt wash buffer. The clarified, DNAse and RNAse treated lysate was mixed with pre-conjugated beads, followed by end-over-end rotation at 4 °C for 14 hours. 30 µl (∼1.5%) of the lysate-bead mix were taken as a size-matched input (SMI) sample and stored at 4 °C. The rest of the antibody-bound lysate was washed twice each with cold low salt wash buffer and cold high salt wash buffer and once with 1x FAST AP buffer (Thermo Scientific, EF0651).

### RNP processing

The antibody-bound lysate was dephosphorylated in two dephosphorylation steps. The first dephosphorylation step was performed as described by Van Nostrand et al. (2016) by adding 100 µl dephosphorylation mix (FastAP buffer (f.c. 1x), FastAP Alkaline Phosphatase (f.a. 8 U; Thermo Scientific, EF0651), SUPERaseIn RNase inhibitor (f.a. 40 U; Invitrogen, AM2696), RQ1 DNase 1 (f.a. 1 U; Promega, M6101) for 15 minutes at 1200 rpm and 37 °C. The beads were washed two times each with cold low salt wash buffer, cold high salt wash buffer and cold PNK buffer. The second dephosphorylation step using PNK, Poly-A-tailing, N3-dUTP labeling and dye labeling of RNA-RBP-complexes were performed as described by Karner et al. (2026). Labeled RNP complexes were eluted at 75 °C for 10 minutes shaking at 1000 rpm in the dark, the supernatant was separated from the beads and stored at -80 °C until the next day. SMI samples were removed from 4 °C storage and eluted by adding 11.25 µl LDS loading buffer (Invitrogen, NP0008) and 4.5 µl 1M DTT, incubating while shaking at 75 °C and 1000 rpm for 10 min, magnetically separating the supernatant, transferring it to a new tube and storing it at -80 °C until the next day.

### SDS-PAGE and transfer

Samples were loaded on a 1.5 mm thick, 10-well 4-12% Bis/Tris gel (Invitrogen, NP0335BOX), SDS-PAGE and transfer were performed as described by Karner et al. (2026) with the modifications of using transfer buffer containing 10% methanol and transfer for 110 minutes at 30 V and 4 °C in the dark using the XCell II ^TM^ Blot Module (Invitrogen, EI9051). The membrane was rinsed briefly in PBS and imaged in a sheet protector using the Odyssey M imager (Licor Bioscience).

### Proteinase treatment, RNA isolation and cDNA synthesis

The membrane was cut at a region 22-42 kDa above the protein of interest: At 76-96 kDa for NONO. The IgG control and SMI samples were cut at the same region as NONO. The nitrocellulose pieces were sliced into small piece and transferred to a new tube. Proteins were digested and RNA was isolated as described by Karner et al. using 90 µl oligo(dt)_25_ dynabeads (Invitrogen, 61002) per sample. RNA was eluted in 7.5 µl TE elution buffer (Tris-HCl pH 7.5 (f.c. 20 mM), EDTA (f.c.1 mM)) at 50 °C for 5 minutes, shaking once at 1350 rpm for 15 seconds. The supernatant was transferred to a clean PCR tube on ice. SMI sample RNA was stored at -80 °C. The remaining samples were used for cDNA synthesis as described by Karner et al. (2026).

### SMI enzymatic processing

The isolated RNA from SMI samples underwent the same enzymatic reactions as the other experimental samples, but after running the samples on the gel and not bead-bound. In between the reactions, the RNA samples were cleaned up using MyOne Silane beads (Invitrogen, 37002D) following an established protocol (Van Nostrand et al. 2016). Samples were not cleaned up after the FastAP treatment, instead, the 25 µl PNK reaction was scaled up to 100 µl and the FastAP reaction product served as a direct input, analogous to the eCLIP protocol established by Van Nostrand et al. (2016). The poly-A-tailing, N3-dUTP end-labeling and dye labeling reactions were performed in the same way and volumes as described above. After incubation with 800CW DBCO, marked SMI RNA was cleaned up using MyOne Silane beads (Invitrogen, 37002D) and eluted in 8 µl RNase-free water. The SMI RNA samples underwent the same cDNA synthesis procedure as the other samples.

### Library preparation

For the library preparation steps, including PCR and bead-based clean-up, all SMI samples and experimental samples were synchronized. PCR was performed as described by Karner et al. (2026), using SMARTer smRNA-seq Kit reagents (Takara, #635030) and custom UMI RT primer and forward and reverse primersThe individual libraries were size selected using AMPure XP beads (Beckman Coulter, A63881) and a sample to bead ratio of 1:1.1. Individual library fragment size distribution and concentration were measured by Tapestation. Libraries were pooled using 10 ng of each individual library. This pooled library was cleaned up again using AMPure XP beads (Beckman Coulter, A63881) with a sample-to-bead ratio of 1:0.9.

### Bead-based cleanup

Sample volumes were adjusted to 100 µl, AMPure XP beads (Beckman Coulter, A63881) were mixed and added in the described ratio. The sample-bead-mix was incubated for 15 minutes at RT. Samples were placed on a magnetic stand at RT for 5 minutes. The supernatant was discarded and 200 µl freshly prepared 80 % ethanol were added for 30 seconds. All supernatant was discarded. This wash was repeated one more time. PCR tubes were placed on the magnetic stand to dry for 7-10 minutes at RT. Samples were eluted in 30 µl elution buffer (QIAGEN, 1014612) at RT for 5 minutes.

### Gel-based cleanup

Due to residual primer dimers, the pooled library was reamplified using the NEBNext Ultra II Q5 master mix (NEB, M0544; 1 cycle of 98C for 1 min, 14 cycles of 98C for 10s and 60C for 20s, 1 cycle of 65C for 5 minutes; following the manufacturer’s instructions) and then size-selected on a 1.5% TAE gel running at 90V until primer dimers ran out. The cut gel region was purified using the Gel and PCR Cleanup Kit (Macherey Nagel, 740609.50).

### Sequencing

The pooled and purified library was sequenced (150 bp) by GENEWIZ (Azenta, Waltham, Massachusetts) using the Illumina NovaSeq X platform. i5 indexes were used for demultiplexing and the 8 nt UMI at i7 was provided as a FASTQ file for PCR duplicate removal.

### Modified eCLIP – Buffers

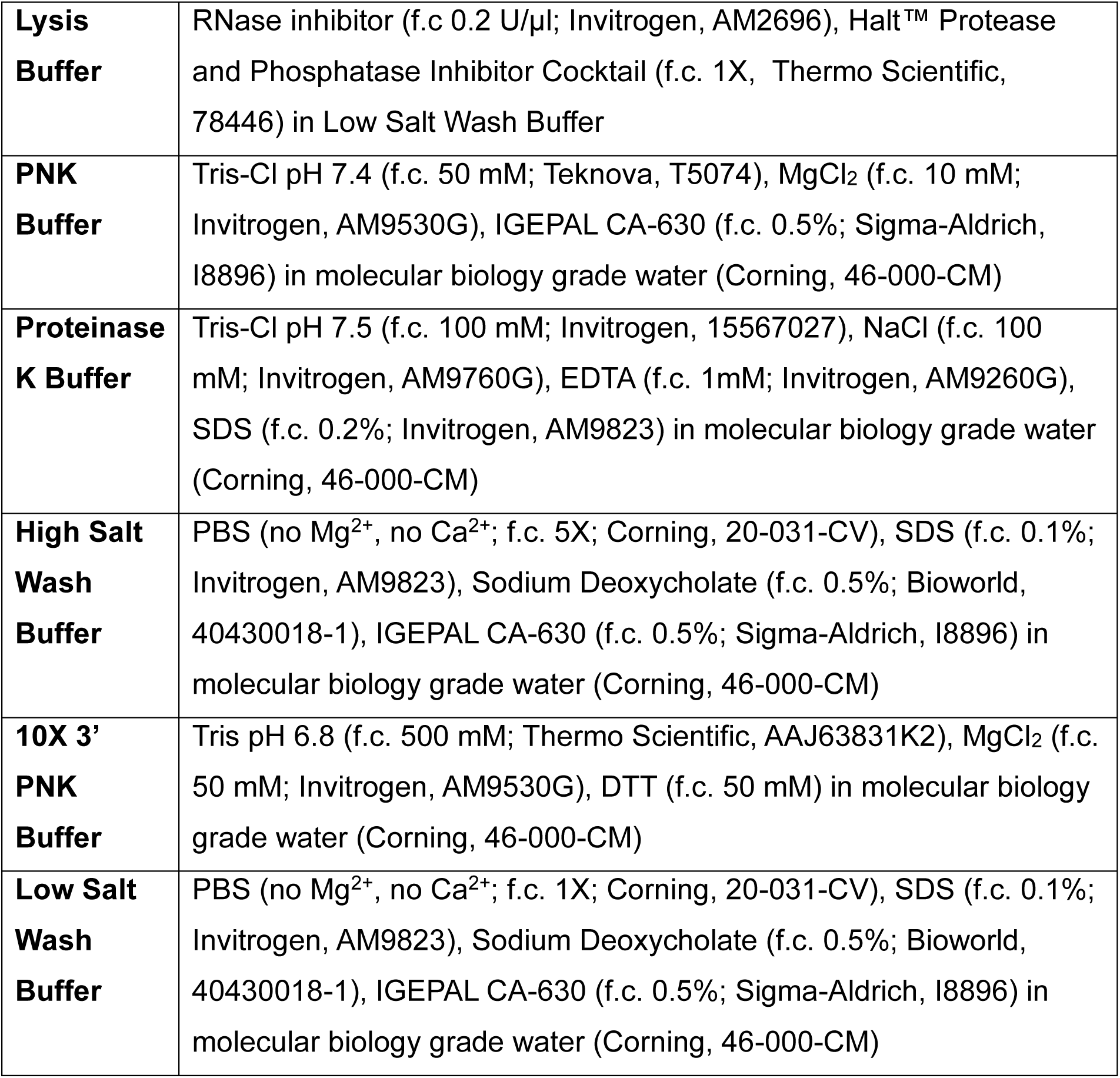

|  |  |
|---|---|
| **Lysis Buffer** | RNase inhibitor (f.c 0.2 U/µl; Invitrogen, AM2696), Halt™ Protease and Phosphatase Inhibitor Cocktail (f.c. 1X, Thermo Scientific, 78446) in Low Salt Wash Buffer |
| **PNK Buffer** | Tris-Cl pH 7.4 (f.c. 50 mM; Teknova, T5074), MgCl<sub>2</sub> (f.c. 10 mM; Invitrogen, AM9530G), IGEPAL CA-630 (f.c. 0.5%; Sigma-Aldrich, I8896) in molecular biology grade water (Corning, 46-000-CM) |
| **Proteinase K Buffer** | Tris-Cl pH 7.5 (f.c. 100 mM; Invitrogen, 15567027), NaCl (f.c. 100 mM; Invitrogen, AM9760G), EDTA (f.c. 1mM; Invitrogen, AM9260G), SDS (f.c. 0.2%; Invitrogen, AM9823) in molecular biology grade water (Corning, 46-000-CM) |
| **High Salt Wash Buffer** | PBS (no Mg<sup>2+</sup>, no Ca<sup>2+</sup>; f.c. 5X; Corning, 20-031-CV), SDS (f.c. 0.1%; Invitrogen, AM9823), Sodium Deoxycholate (f.c. 0.5%; Bioworld, 40430018-1), IGEPAL CA-630 (f.c. 0.5%; Sigma-Aldrich, I8896) in molecular biology grade water (Corning, 46-000-CM) |
| **10X 3’ PNK Buffer** | Tris pH 6.8 (f.c. 500 mM; Thermo Scientific, AAJ63831K2), MgCl<sub>2</sub> (f.c. 50 mM; Invitrogen, AM9530G), DTT (f.c. 50 mM) in molecular biology grade water (Corning, 46-000-CM) |
| **Low Salt Wash Buffer** | PBS (no Mg<sup>2+</sup>, no Ca<sup>2+</sup>; f.c. 1X; Corning, 20-031-CV), SDS (f.c. 0.1%; Invitrogen, AM9823), Sodium Deoxycholate (f.c. 0.5%; Bioworld, 40430018-1), IGEPAL CA-630 (f.c. 0.5%; Sigma-Aldrich, I8896) in molecular biology grade water (Corning, 46-000-CM) |

### Modified eCLIP – Indexed forward primers (IDT)

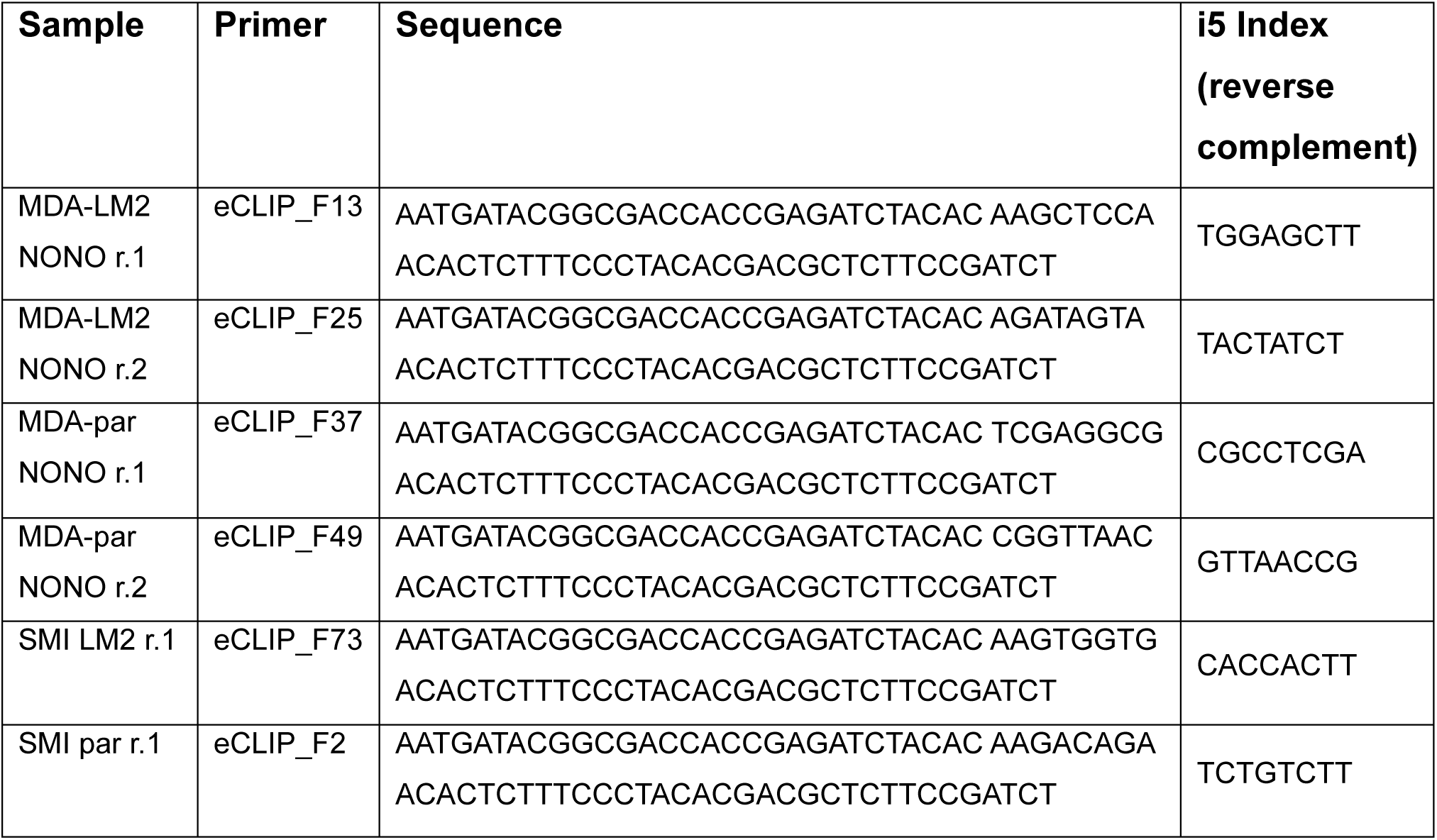

### CLIP-seq data analysis

Raw sequencing data from MDA-MB-231-LM2 and MDA-MB-231 parental NONO eCLIP experiments were first processed by appending unique molecular identifiers (UMIs) to reads using a custom Python script. Processed reads were then analyzed with the CLIP Tool Kit (CTK) pipeline (Shah et al. 2017). This pipeline included adapter trimming with *cutadapt* (v4.9; Martin 2011), alignment to the human reference genome (hg38) using *bwa* (v0.7.12-r1039; Li and Durbin 2009), PCR deduplication with *UMICollapse* (https://github.com/Daniel-Liu-c0deb0t/UMICollapse; Liu 2019), and peak calling. Biological replicates were pooled prior to performing CIMS (Crosslinking-Induced Mutation Sites) analysis to identify nucleotide deletions indicative of direct protein-RNA crosslinking sites. High-confidence NONO binding sites (false discovery rate < 10%, fold change > 10) were stored in browser extensible data (BED) format and annotated to genomic features using *bedtools intersect* (v2.31.1; Quinlan and Hall 2010). Corresponding size-matched input (SMI) control samples for each eCLIP library were processed through the same pipeline up to PCR deduplication to generate BAM files.

To compare MDA-MB-231-LM2 and MDA-MB-231 parental NONO binding sites, CIMS peak sets from each cell line were merged into a strand-specific master peak list using *bedtools merge* (Quinlan and Hall 2010). Peak counts were generated with *bedtools intersect* by mapping individual peak BED files to this master list. For SMI control samples, gene-level counts were obtained with *featureCounts* from the *subread* package (v2.0.6; Liao et al. 2014). Peaks in the master list were mapped to genes, enabling integration of SMI gene-level counts with eCLIP peak counts. Differential analysis between cell lines was performed using logistic regression on CLIP peak counts against SMI control counts for each detected CIMS binding site.

### Track plot visualizations

We aligned the raw fastqs from RNAseq to hg38 with STAR (Dobin et al. 2013) to generate true optimal alignments. BAM files were then converted to bigwigs with bamCoverage (Ramirez et al. 2016), using FPKM normalization and a binsize of 50bp. We combined all bigwigs from group replicates with bigwigAverage (Ramirez et al. 2016) to generate a single pileup for each cell background and gRNA, filtering out regions included in the ENCODE hg38 blacklist (Amemiya et al. 2019). These representative profiles were used alongside the eCLIP CIMS bed files for visualization through the plotgardener package (Kramer et al. 2022).

### Fluorescent immunohistochemistry analysis of CD31 signal in lung tumor nodules

Lung tissue sections (4 µm thick) from in vivo experimental metastasis assays were deparaffinized as follows: the slides were incubated twice in xylene (10 min each), followed by 2 incubations in 100% ethanol (5 min each), 1 incubation in 95% ethanol (5 min), 1 incubation in 75% ethanol (5 min), and finally washed twice in tap water before being immersed in 1x PBS. Antigen retrieval was performed by steaming the slides in freshly made 1x citrate buffer (pH 6; Sigma, cat# C9999-1000ML), using the IHC-Tek Epitope Retrieval Steamer (IHC World, cat. # IW-1102A), according to the manufacturer’s instructions. Following antigen retrieval, the slides were washed 3x in 1xPBS, then permeabilized in freshly made 0.5% Triton-X (in 1xPBS) for 20 min, followed by another 3 washes in 1x PBS. The lung tissues were circled using a PAP pen (Abcam, cat. # ab2601), then incubated in freshly made blocking buffer 5% goat serum (Sigma-Aldrich, cat. # G9023-10ML) in 1x PBS for ∼1h at room temperature. Then the tissues were incubated with rat anti-CD31 antibody (American research products, cat.# DIA-310, 1:100 dilution in blocking buffer) overnight at 4C. The following day, the slides were washed 5x in 1x PBS (5 min each), then incubated for 2h at room temperature with goat anti-rat Alexa Fluor 555 antibody (Thermo Fisher Scientific, cat. # A21434; 1:200 dilution in blocking buffer), followed by 3x washes in 1x PBS (10 min each; second wash had DAPI diluted to 1 µg/mL). After the washes, the slides were mounted using Prolong Gold Antifade reagent (Fisher Scientific, cat. #P36930) and left to dry overnight in the dark at room temperature. The following day, the coverslips were sealed using nail polish.

Slides were imaged on the SLIDEVIEW VS200 Universal Whole Slide Imaging Scanner (Olympus) with a 20X, 0.8x N.A. objective in the DAPI, TRITC (anti-CD31) and Cy5 channels. The whole slide .vsi images were opened in QuPath version 0.60 (Bankhead et al. 2017) and tumor nodules were manually outlined as regions of interest (ROIs) using the DAPI staining, based on the distinct, larger and irregular nuclear morphology of the human breast cancer cells compared to the neighboring mouse lung tissue. For each lung slice, 25 tumor nodules were randomly chosen and outlined. These ROIs were exported to ImageJ version 1.54k (only the TRITC channel which had the anti-CD31 staining) and all signal outside the ROIs was removed with the “Clear Outside” command. The resulting images were then imported in the ilastik software version 1.4.1.post1 (Berg et al. 2019) and a machine learning, pixel classifier model was trained for the blood vessel segmentation (CD31+ areas). The segmented CD31+ areas were then analyzed using a custom script in ImageJ to quantify the percent vessel area. The resulting data was unblinded and plotted using GraphPad Prism version 10.4.1.

### Code availability

The vessel segmentation machine learning model and other custom image analysis code used in this study are available from our GitHub repository: https://github.com/ImageAnalysis-RockefellerUniversity/Pinzaru_et_al.

## Data Availability Statement

NC1 vs. NONO sg1, NONO sg3 RNAseq data in MDA-LM2 and MDA-Par cells are uploaded to the GEO repository under the accession number GSE312081. NONO eCLIP data in MDA-LM2 and MDA-Par cells are uploaded to the GEO repository under the accession number GSE312330.

## Acknowledgements

The authors thank the members of the Tavazoie labs for helpful discussions that improved this work. We additionally thank Dr. Isabel Kurth for insightful comments and edits to the prior version of this manuscript. This work was supported by grants from the National Cancer Institute of the National Institutes of Health under award numbers R01CA257153 (to SFT, AMP, AMR, ST, BS, PO) and U54CA261701 (to SFT, AMP, AMR, WM, AM, KFY), as well as the Black Family Metastasis Center (to SFT, AMP, AMR, WM, AM, KFY). AMR was supported by a Boehringer Ingelheim Fonds MD fellowship. We thank Dr. Aiste Baleisyte and the Friedman laboratory for assistance with and use of their whole slide imaging scanner. We are grateful to Dr. Neil Neumann and Dr. Jess Posada for technical advice on the immunohistochemistry analysis. We thank Dr. Ved Sharma from Rockefeller University’s Bio-Imaging Resource Center, RRID:SCR_017791, for help with image analysis. We thank the Genomics Resource Center, RRID:SCR_020986, for help with mRNA-seq. Biorender was used to create some of the schematics in the figures, including Figure 4G.

---

**Figure 1–figure supplement 1:**
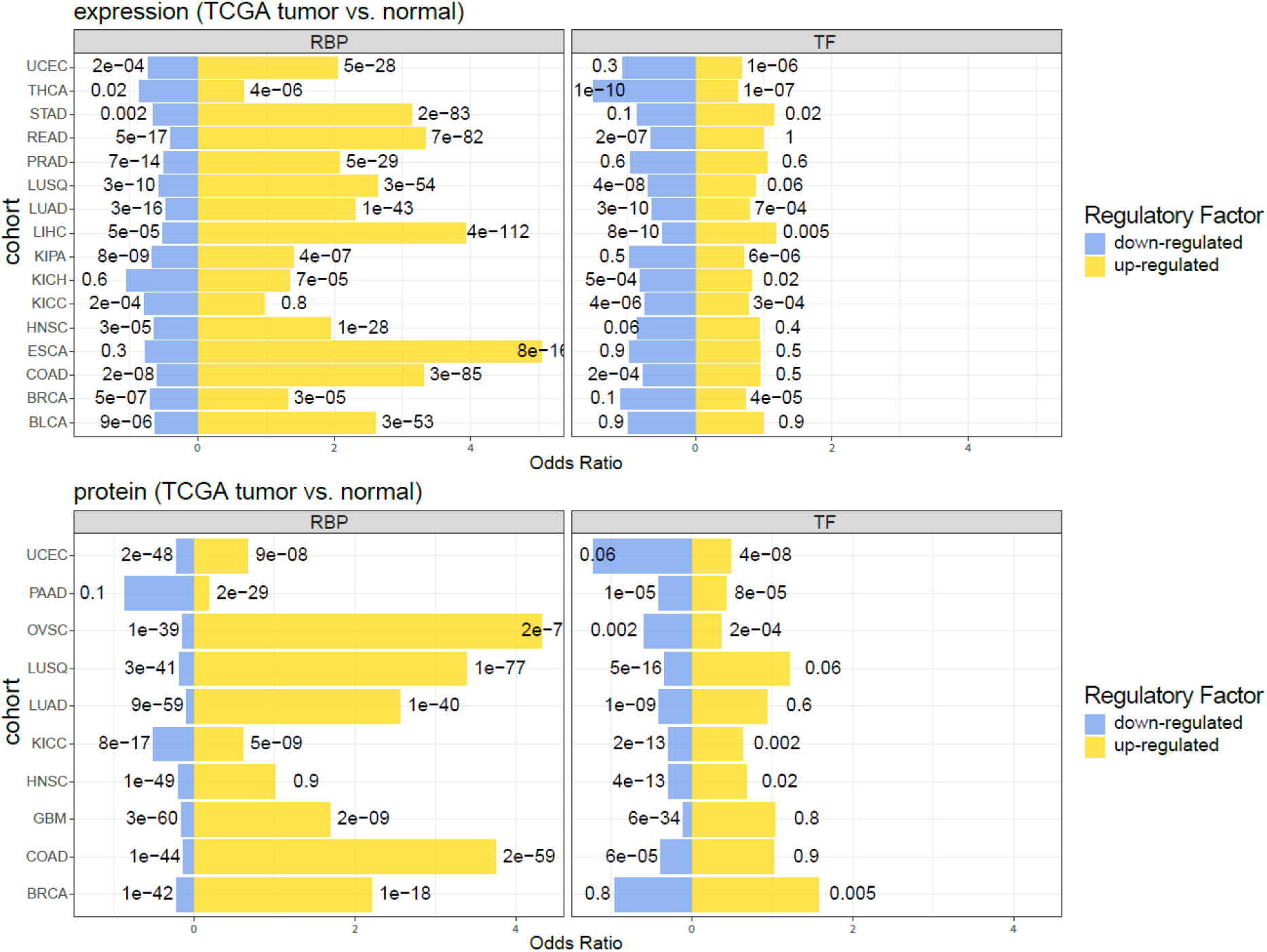
RBPs are more likely to be significantly up-regulated than TFs across multiple tumor-normal comparisons. The odds of RBPs (left panel) or TFs (right panel) being up-regulated (yellow) or down-regulated (blue) relative to all protein-coding genes are shown. Odds ratio X-axis > 1 (or < 1) implies over-representation (or under-representation). The number of genes differentially expressed (FDR< 0.05) based on transcriptomic data (top panel) or proteomic data (bottom panel) across cancers (rows) are used to compute the odds ratio using a Fisher’s exact test (p-values are shown).

**Figure 1–figure supplement 2:**
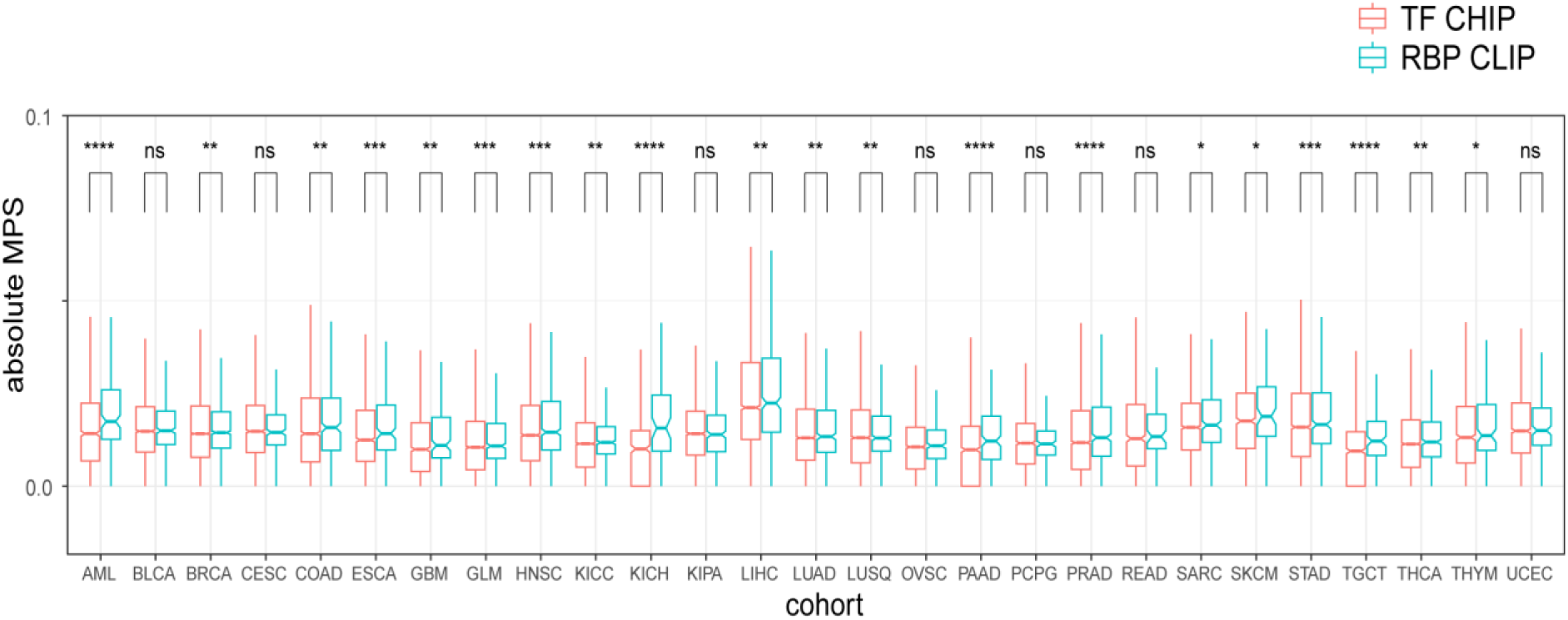
RBP-associated modules are more dysregulated than TF-associated modules. Absolute module perturbation scores (MPS) of TF- or RBP-associated modules defined based on binding to the genome or transcriptome, respectively. P-values from a directional Mann-Whitney test are indicated (p < 0.001 ***; p < 0.01 **; p < 0.05 *; n.s not significant).

**Figure 1–figure supplement 3:**
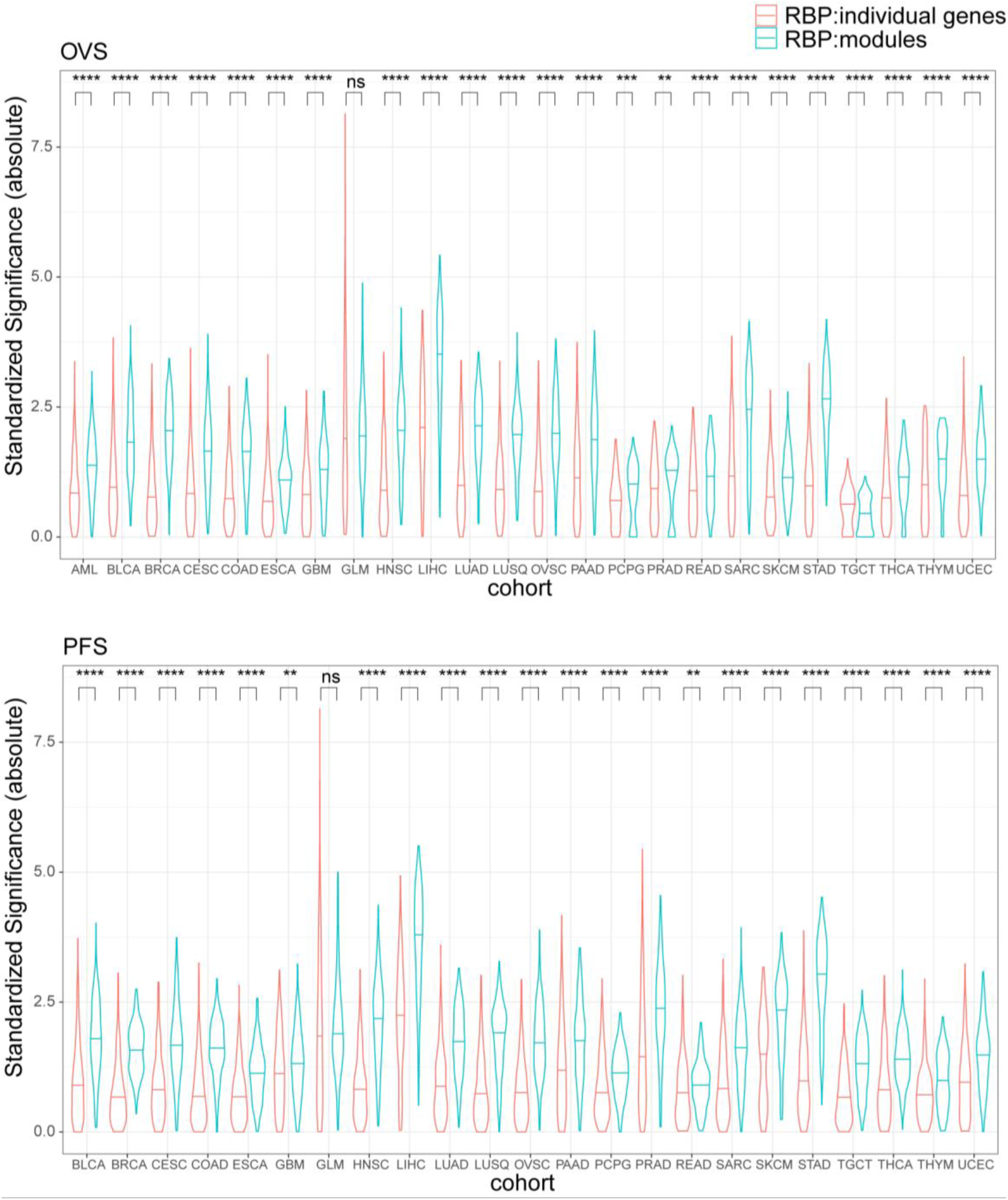
RBP-related gene modules are significantly more effective at stratifying patients when compared to individual RBP gene expression changes in the vast majority of the TCGA cohorts. Violin plots show comparisons between the distributions of the absolute standardized significance scores (Wald statistic; Y-axis) from survival stratification based on the expression of individual genes (red) and their corresponding modules (blue; Wald statistic summarized by Stouffer’s method) in individual cohorts (labels indicated on the X-axis) for overall survival (OVS) and progression-free interval survival (PFS). P-values from a directional Mann-Whitney test are indicated (p < 0.001 ***; p < 0.01 **; p < 0.05 *; n.s not significant).

**Figure 1–figure supplement 4:**
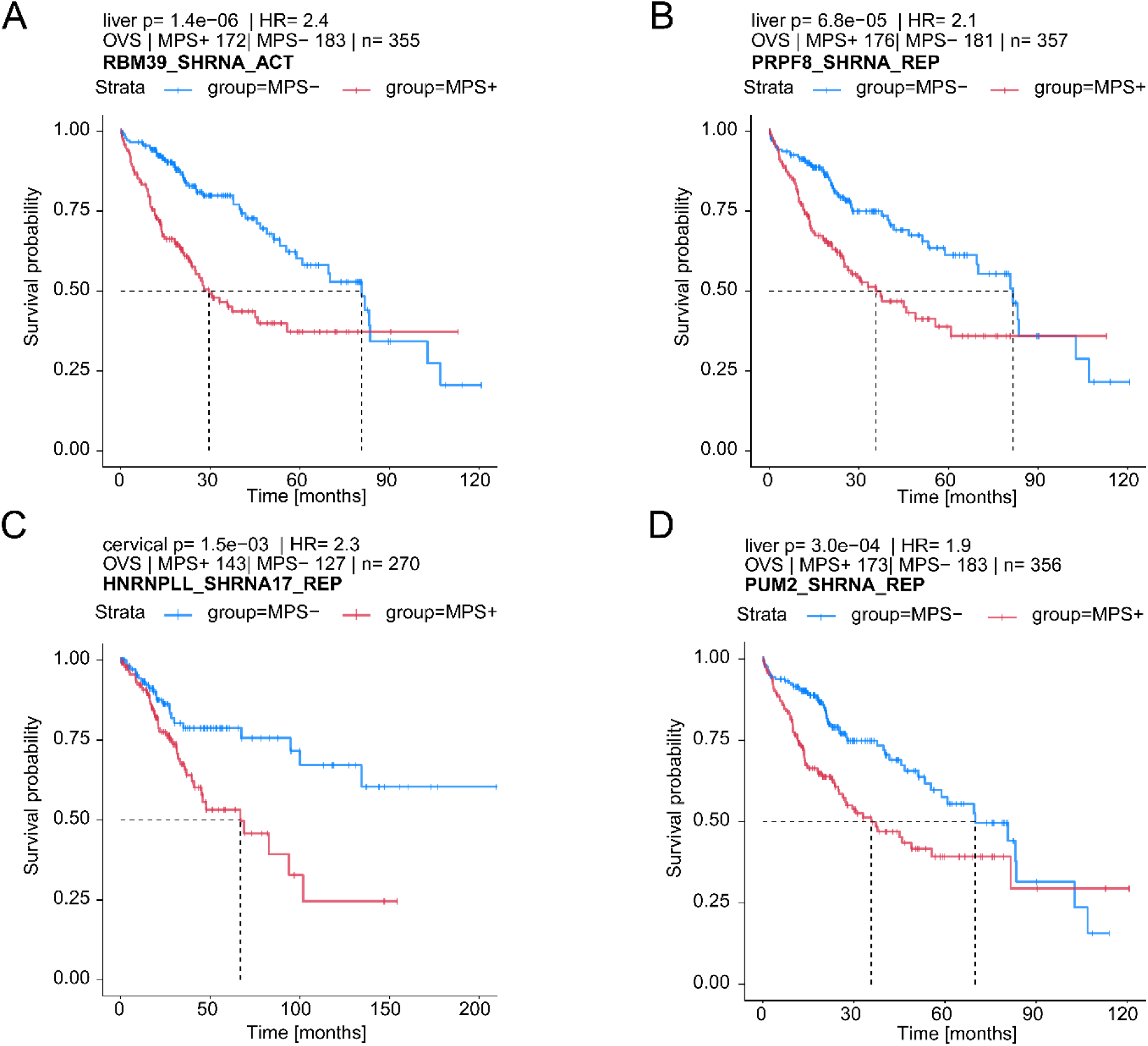
Kaplan-Meier plots exemplifying RBP module perturbations predicting overall survival (OVS) in different cancer cohorts. **(A)** Significant activation (MPS+) of a module associated with *RBM39* (RBM39_SHRNA_ACT) conferred worse prognosis in liver cancer. **(B)** Significant activation (MPS+) of a module associated with *PRPF8* (PRPF8_SHRNA_REP) conferred worse prognosis in liver cancer. **(C)** Significant activation (MPS+) of a module associated with *HNRNPLL* (HNRNPLL_SHRNA_REP) conferred worse prognosis in cervical cancer. **(D)** Significant activation (MPS+) of a module associated with *PUM2* (PUM2_SHRNA_REP) conferred worse prognosis in liver cancer. HR – hazard ratio. ACT – activated, REP – repressed.

**Figure 1–figure supplements 5:**
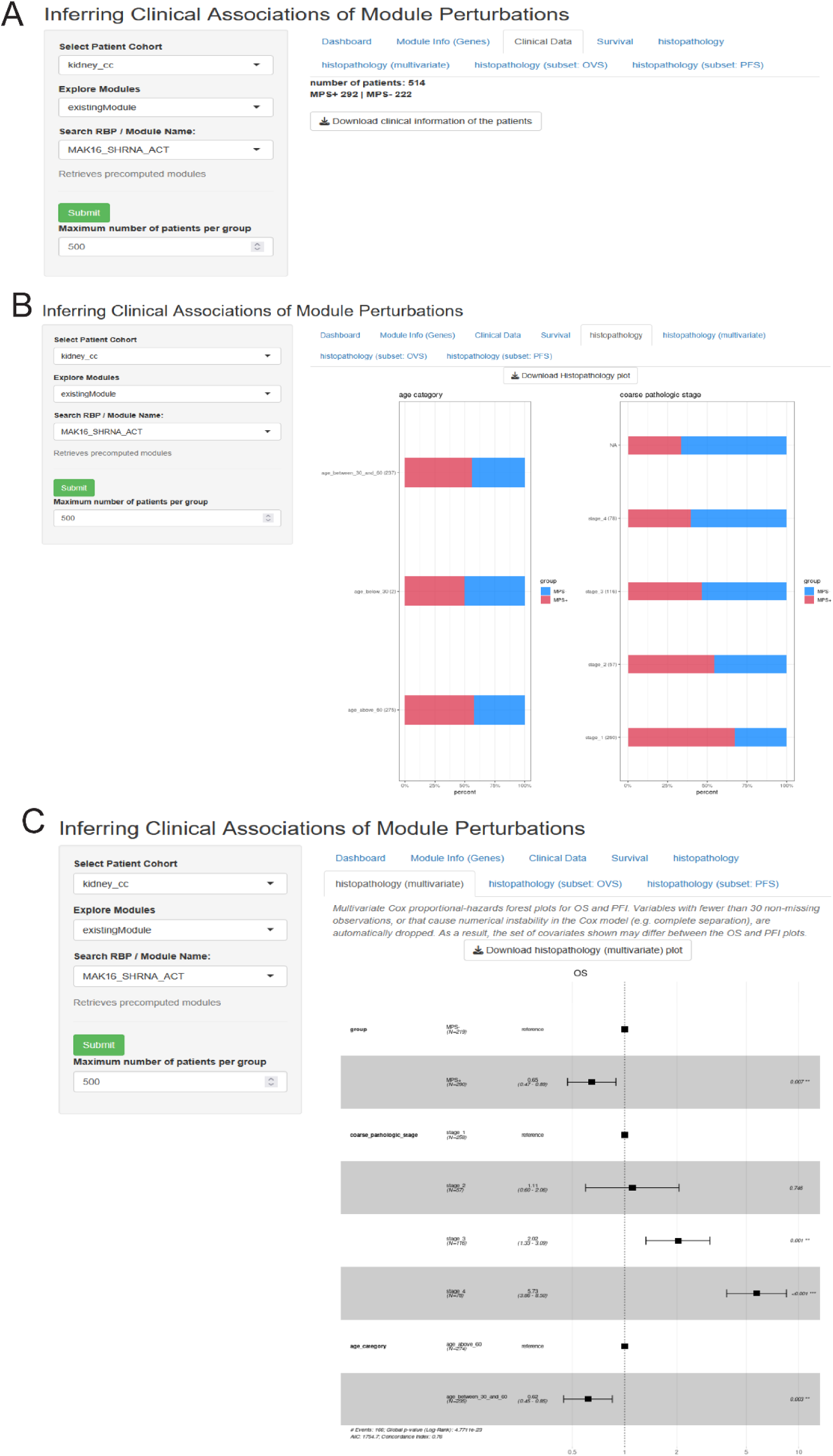
Showcasing the iCAMP Shiny app functionality. **(A)** Screenshot of tab allowing download of patient clinical information associated with the module MAK16_SHRNA_ACT in kidney clear cell renal carcinoma (kidney_cc). **(B)** Screenshot detailing patient distribution across age categories and coarse pathologic stage, as well as the relative MPS+ vs MPS- representation within each subcategory. **(C)** Screenshot showing the multivariate analysis with respect to age and stage associated with the module MAK16_SHRNA_ACT in kidney clear cell renal carcinoma.

**Figure 2–figure supplement 1:**
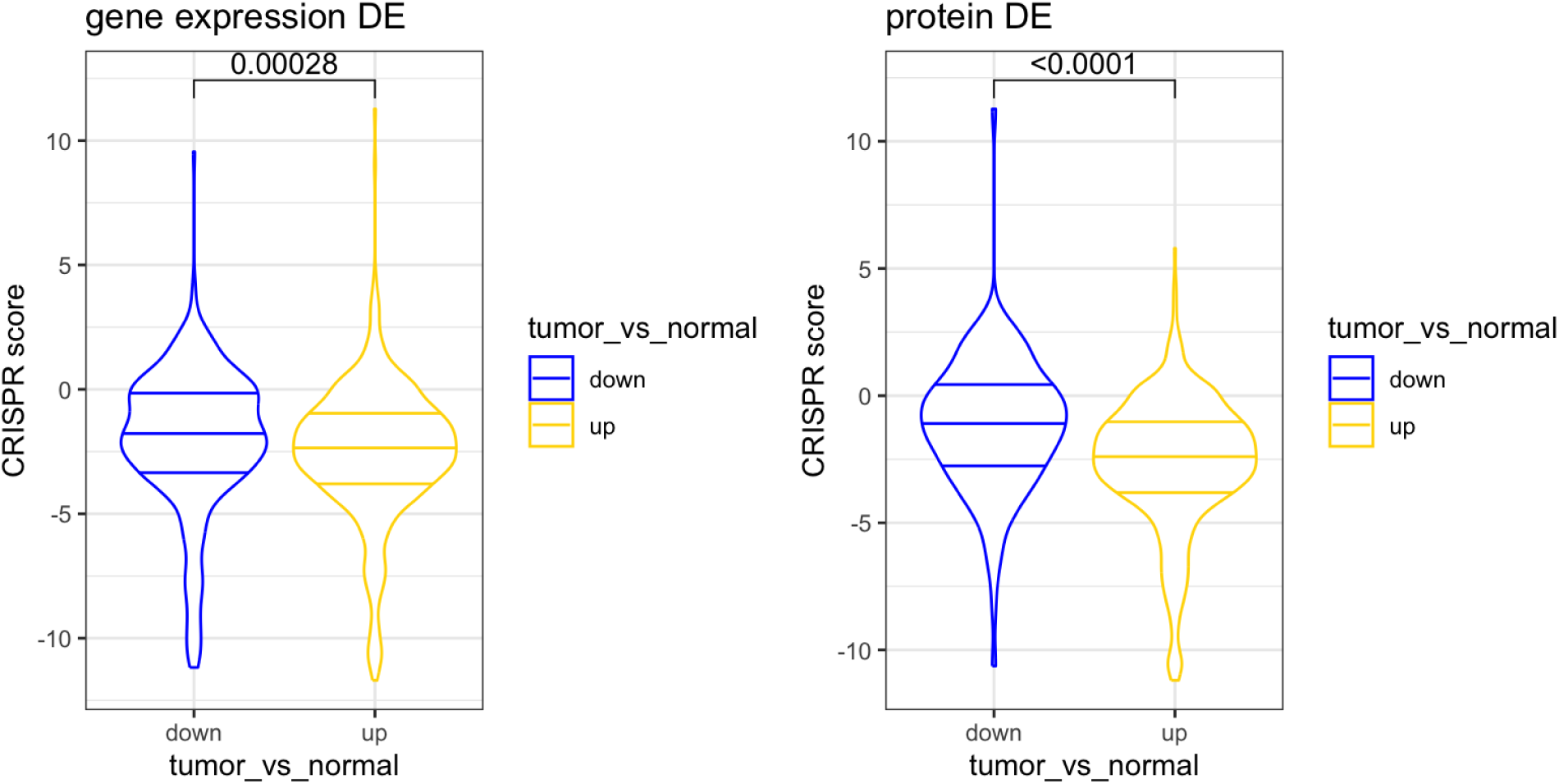
Violin plots showing the distribution of CRISPR scores from the pan-RBP screen for genes that are down-regulated or up-regulated in breast cancer samples. Shown are tumor-normal comparisons at mRNA level (left; number upregulated = 531, number downregulated = 337) and protein level (right; number upregulated = 619, number downregulated = 132) from breast cancer data in TCGA. P-values are from Mann-Whitney tests; DE – differential expression.

**Figure 2–figure supplement 2:**
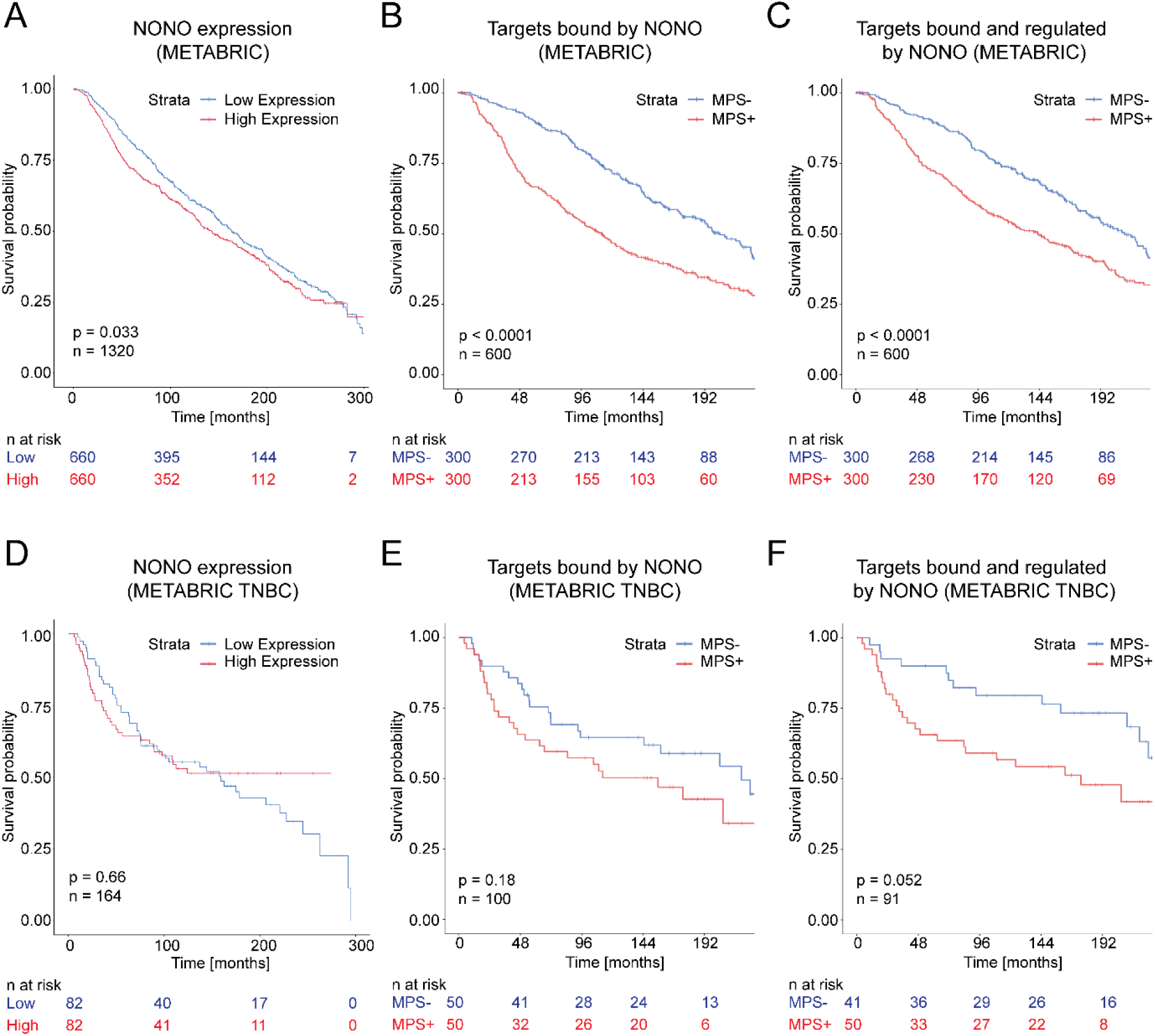
Perturbations in the downstream regulatory network controlled by NONO significantly correlate with survival in METABRIC and METABRIC TNBC cohorts. Overall survival analysis of breast cancer patients in the METABRIC cohort (A-C) and breast cancer patients in the METABRIC cohort with triple-negative breast cancer (TNBC; D-F) stratified by NONO expression (A, D), stratified by the module containing targets bound by NONO (4852 targets; B,E) and stratified by the module containing targets bound and regulated by NONO (469 targets; C,F).

**Figure 3–figure supplement 1:**
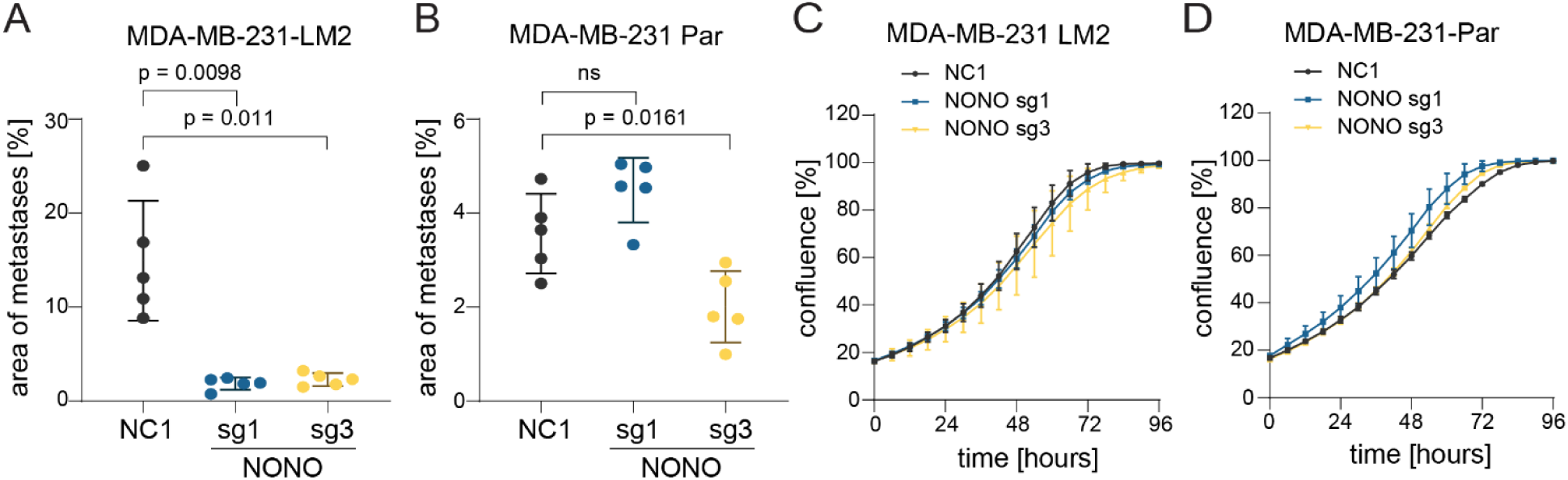
NONO KD significantly reduces the area of lung metastases in mice injected with highly metastatic MDA-LM2 cells in a cell proliferation-independent manner. **(A,B)** Area of metastases as percent of the total lung area for *in vivo* experiments in Figure 3. Error bars represent standard deviation. Area quantification of metastases and lung tissue was performed using QuPath (RRID:SCR_018257). Two-tailed Welch’s t-test was used to assess statistical significance. Error bars represent standard deviations. **(C,D)** Proliferation monitored using the Incucyte system over 4 days (n=3 independent experiments; each experiment plated in 6 technical replicates). Cell confluence was measured every 6 hours. Error bars represent standard deviations.

**Figure 3–figure supplement 2:**
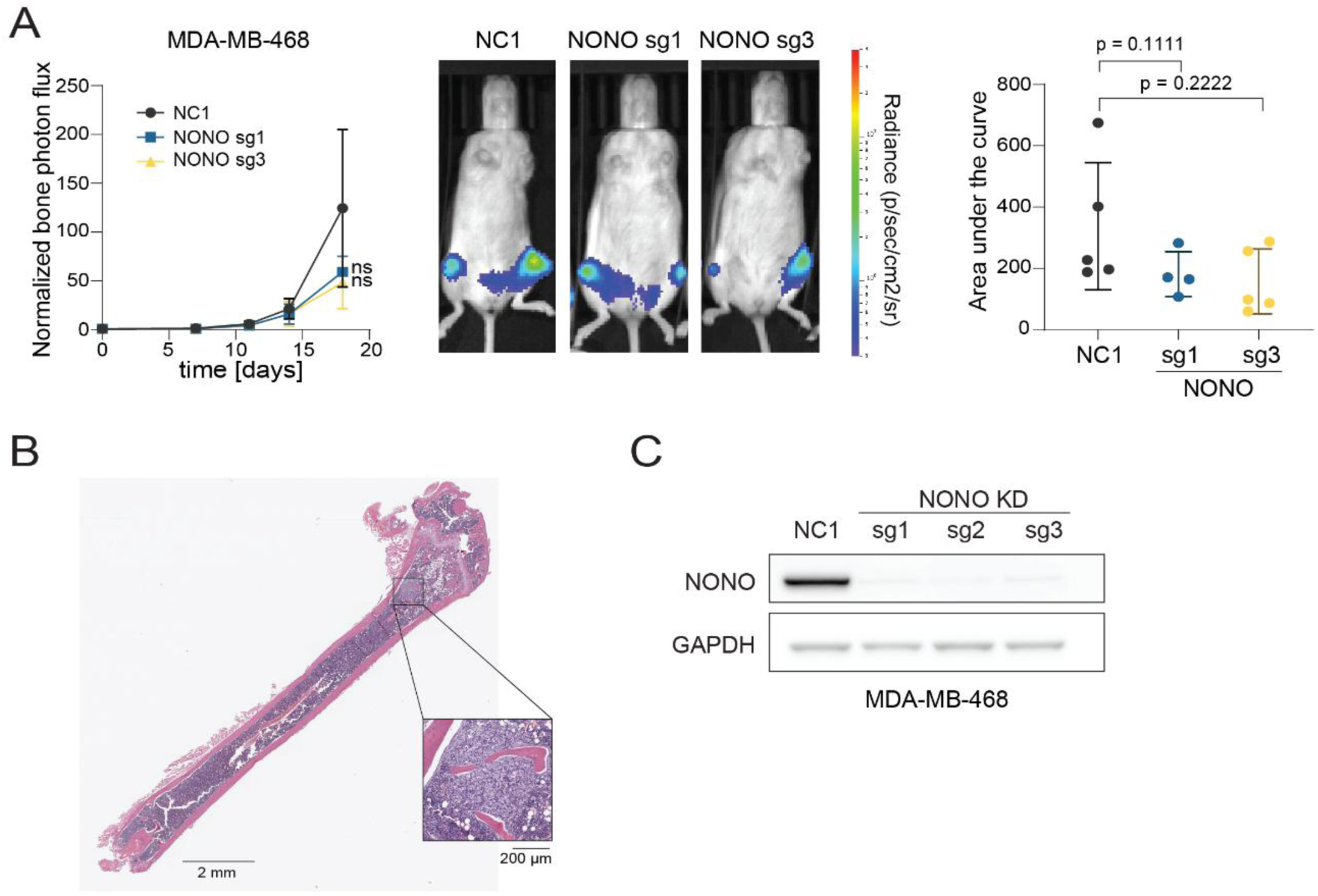
NONO knockdown might reduce bone metastasis of MDA-MB-468 cells. **(A, left)** Normalized bone photon flux of femurs of NSG mice injected with 50000 MDA-MB-468 cells into the caudal artery, measured every 4-7 days using IVIS. One mouse in the NONO sg1 group died two days after injection and was excluded from the analysis; n = 4-5. To test whether NONO KD influences bone metastatic growth, the significance of the interaction of NONO KD and time as variables was tested using two-way ANOVA, with the following results: p = 0.1527 (NONO sg1 vs. NC1) and p = 0.0765 (NONO sg3 vs. NC1). Error bars represent standard deviations. **(A, middle)** Representative images of mice with bone metastases at the endpoint. **(A, right)** Area-under-the curve analysis of normalized bone photon flux over time. Two-tailed Mann-Whitney U-test was used to assess statistical significance. Error bars represent standard deviations. **(B)** Example image of bone metastasis confirmed by histology using H&E staining after decalcification of the bone. Area with metastatic nodule is magnified for visualization. Note that we did not find one section per bone to be representative due to smaller number of nodules than in lungs and greater variation of section quality. The bone shown here was retrieved from a mouse injected with NC1 MDA-MB-468 cells. **(C)** Western blot analysis for NONO KD validation in MDA-MB-468 cells.

**Figure 4–figure supplement 1:**
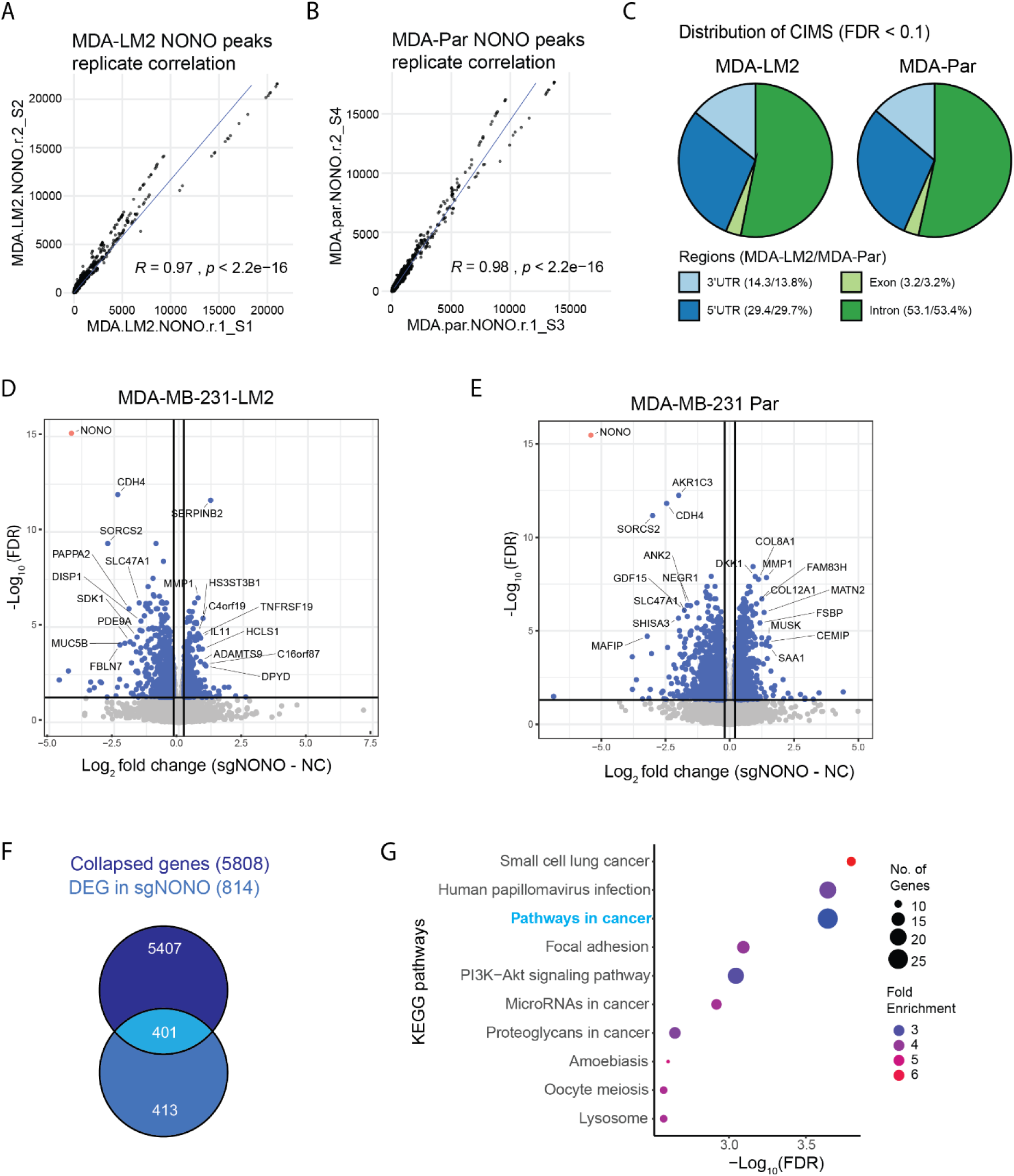
Overlap of eCLIP and RNAseq experiments reveals NONO targets in MDA-LM2 and MDA-Par cells. **(A)**. Replicate correlation for MDA-MB-231-LM2 eCLIP replicates 1 and 2 of the experiment shown in Figure 4B. **(B)** Replicate correlation for MDA-MB-231 Parental NONO eCLIP replicates 1 and 2 of the experiment shown in Figure 4B. **(C)** Pie charts for distribution of NONO binding (as indicated by CIMS tags) on different pre-mRNA regions in LM2 and parental cells. **(D)** Volcano plot showing the gene expression differences of NONO KD (sgNONO) versus control cells (NC) in MDA-LM2 cells. *NONO* is highlighted in red. Shown in blue are genes with Ilog2FCI > 0.2 and FDR < 0.05. **(E)** Volcano plot showing the gene expression differences of NONO KD (sgNONO) versus control cells (NC) in MDA-Par cells. *NONO* is highlighted in red. Shown in blue are genes with Ilog2FCI > 0.2 and FDR < 0.05. **(F)** Integrating RNAseq (light blue; FDR < 0.01) and eCLIP (dark blue; FDR < 0.01) data revealed 401 NONO targets that were differentially bound by NONO in MDA-LM2 and MDA-Par cells based on eCLIP CIMS profiles and also differentially expressed in NONO KD vs NONO-expressing MDA-MB-231-LM2 cells by RNAseq. **(G)** KEGG pathway analysis of 401 differentially expressed genes in NONO-depleted cells in Par versus LM2 cells (FDR < 0.01) that also show differential NONO CIMS profiles (FDR <0.01) between MDA-Par and MDA-LM2 cells; see (F). The pathway analysis was performed using the ShinyGo app, version 0.82 (https://bioinformatics.sdstate.edu/go82).

**Figure 4–figure supplement 2:**
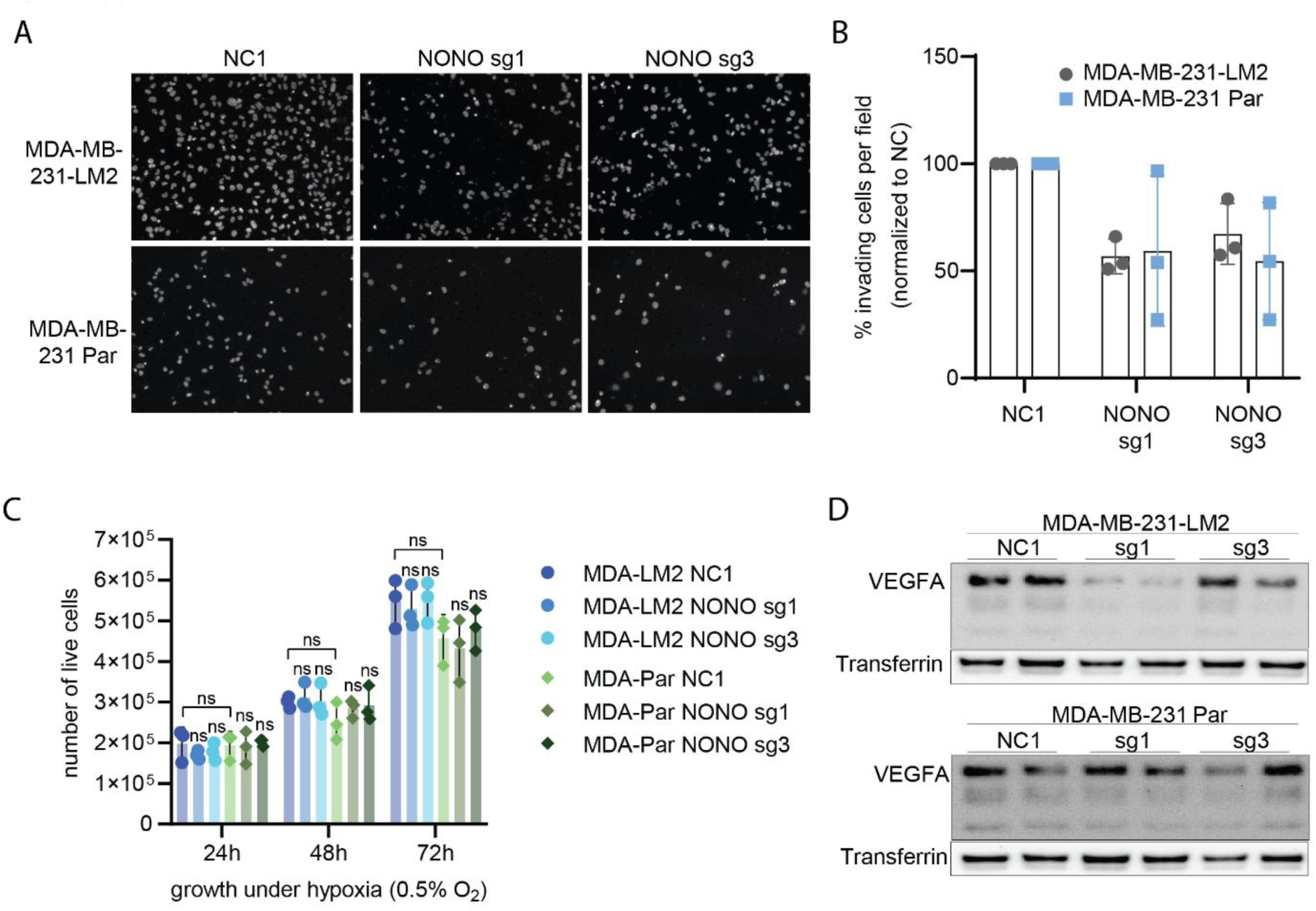
NONO seems to promote invasion in MDA-LM2 and MDA-Par cells but does not seem to affect growth under hypoxia *in vitro*. **(A)** Representative, median images of invaded cells in transwell invasion assays: Three independent experiments in the MDA-MB-231 and MDA-MB-231-LM2 cell lines were performed. Each experiment includes three biological replicates per condition. 11 regions of the bottom transwell chamber were imaged per replicate. Outliers were not removed. **(B)** Invaded cells per region normalized to NC1 for each cell line and experiment. **(C)** Proliferation under hypoxia. Chart represents one experiment with three biological replicates. 100000 cells per well were seeded and grown under 0.5% O_2_ for different durations. 7 areas per replicate were counted twice in trypan blue to analyze the number of live cells. Error bars represent standard deviations. **(D)** Representative western blots showing VEGFA and transferrin levels in the conditioned media of MDA-MB-231-LM2 and parental cells, in control (NC1) and NONO-depleted conditions (sg1 and sg3).

**Figure 4–figure supplement 3:**
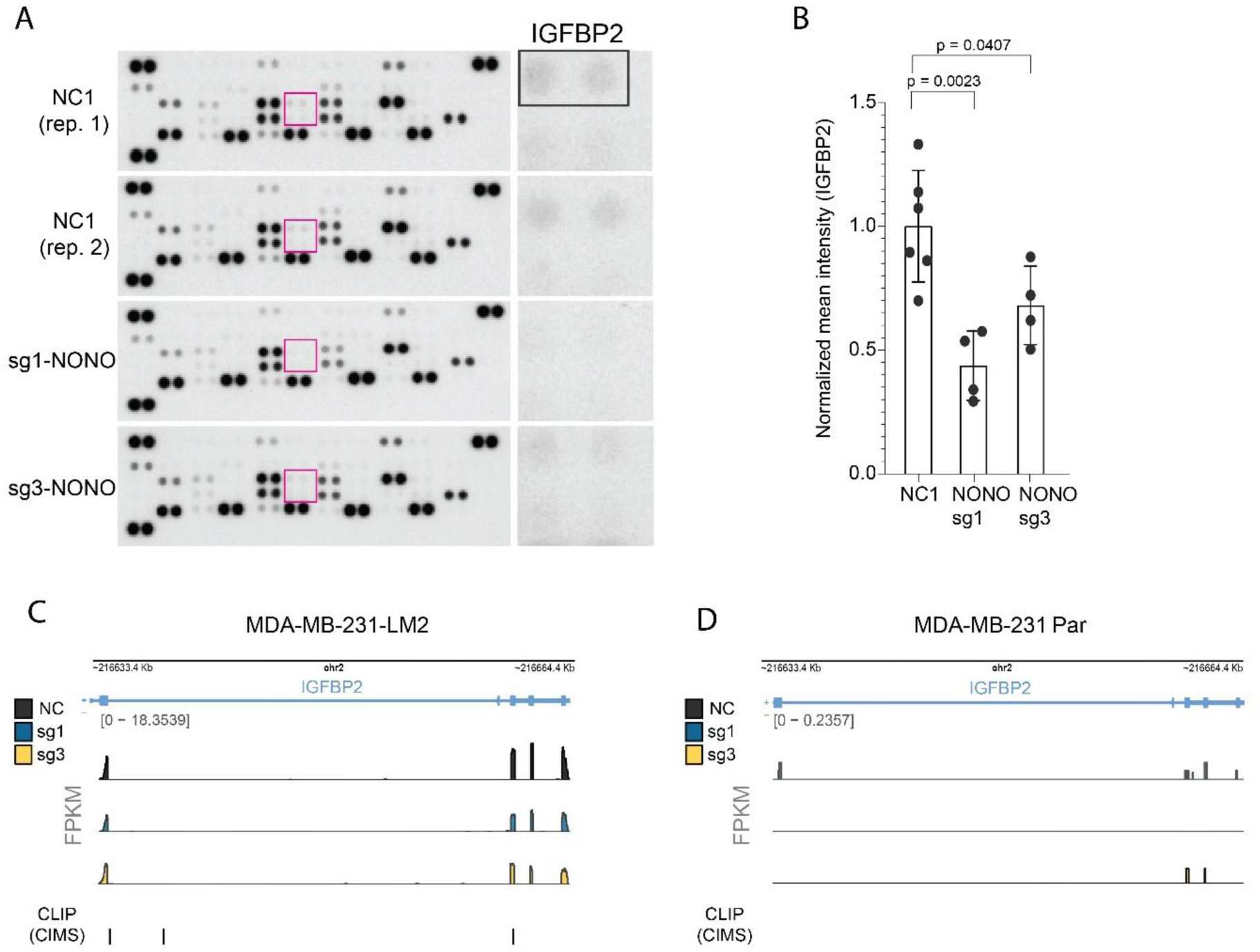
NONO appears to regulate IGFBP2 in highly metastatic breast cancer cells. **(A)** Representative images of membranes from the Proteome Profiler Human Angiogenesis Array Kit incubated with conditioned media collected from MDA-MB-231-LM2 cells with the indicated treatments. **(B)** Quantification of signal from the array membranes in A (background signal was subtracted and then the signal was normalized to the average of the NC cells per experiment); two independent biological replicates with two technical replicates each for the NONO knockdown cells; three independent biological replicates with two technical replicates each for NC cells; unpaired Student’s t-test. (**C-D**) Tracks showing the RNA-seq signal (FPKM) and CLIP signal (CIMS) across the *IGFBP2* gene in MDA-MB-231-LM2 and parental cells, in control (NC1) and NONO-depleted conditions (sg1 and sg3).

**Figure 4–figure supplement 4:**
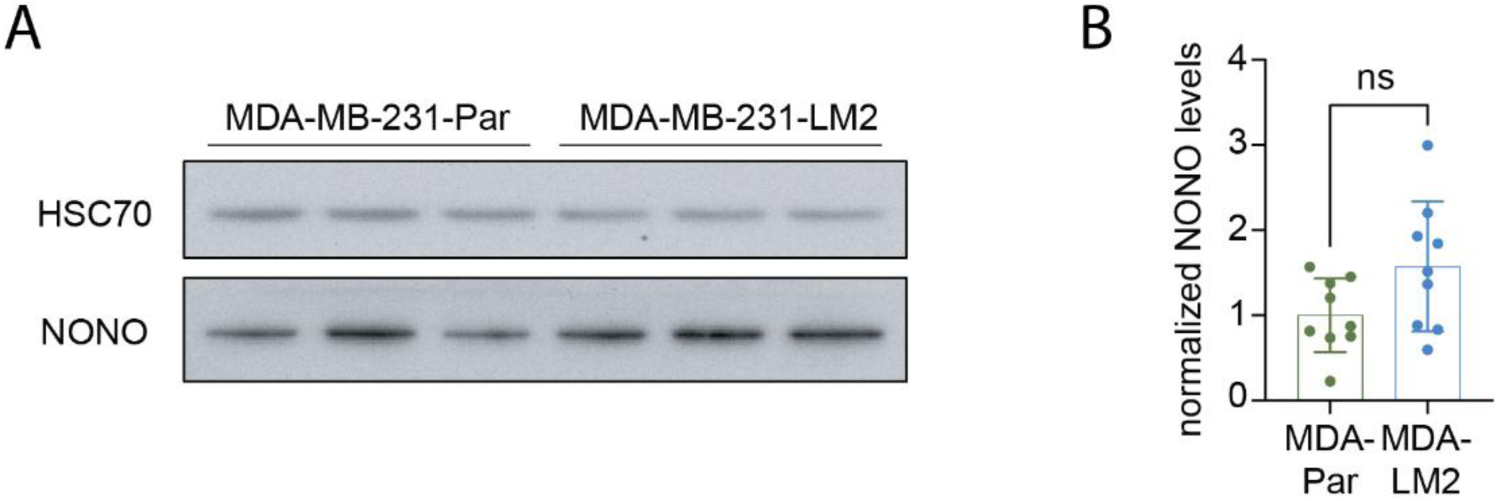
Western Blot analyses assessing NONO levels in MDA-MB-231 versus MDA-MB-231-LM2 cells. **(A)** Representative image of Western Blot. (**B)** Quantification of NONO expression, normalized to HSC70 and to the average of normalized NONO expression in MDA-MB-231 parental cells per experiment. Band intensities were measured using ImageJ/Fiji (RRID:SCR_002285). Data represents three experiments performed in biological triplicates per cell line. Statistical significance was tested using a two-tailed unpaired t-test (p = 0.0676).

